# Cross-population single-cell analysis identifies shared and subset-dependent monocyte transcriptional responses in asymptomatic falciparum malaria

**DOI:** 10.64898/2026.12.04.771525

**Authors:** Annaliese K Mapp, Maneiqua C. Marshall, Oluwatobi Fijabi, Adeola O Ayoola, Batreda Raditsas, Sha’Myia Burgess, Omeika Hogg, Muyiwa S. Adegbaju, Bolaji N. Thomas, Olusola Ojurongbe, Olanrewaju B. Morenikeji

## Abstract

Asymptomatic *Plasmodium falciparum* infection provides a setting in which to define monocyte responses to persistent parasite exposure without acute febrile disease. We analyzed single-cell transcriptomes from 126 Fulani and Mossi children using participant-level models adjusted for age, sex and batch. An equally weighted analysis of the two populations identified 41 CD16-monocyte genes with concordant infection effects, combining lower expression of antigen-presentation genes with higher *S100A8*, *S100A9* and *IMPDH1* expression. Seventeen regulator-target expression summaries were associated with infection, including overlapping RFX programs. Direct comparison of CD14 and CD16 monocytes from 94 children identified nine subset-by-infection interactions, including *CALHM6* and *HLA-DPB1*. Aggregate expression of 39 signature genes was also associated with infection in CD14 monocytes. Adjustment for the published M2 module changed the CD16 association by 2.52%. In independent whole blood, a predefined 37-gene summary showed no detectable association with asymptomatic infection in 14 paired participants, and nine- and 11-gene panels showed no significant associations with severe malaria syndromes in 79 clinical samples. Paired CD14 profiles identified *TNFSF15*, *HBA1* and *MT2A* differences during convalescence. These findings resolve a shared monocyte transcriptional component and selective differences between subsets, linking asymptomatic malaria to coordinated variation in antigen presentation, inflammatory regulation and nucleotide metabolism.

## Introduction

*Plasmodium falciparum* remains a major cause of childhood morbidity and mortality, although blood-stage parasitemia can persist without overt disease in malaria-endemic populations [1, 2]. Clinical susceptibility reflects interactions among parasite biomass, microvascular sequestration, erythrocyte injury, host genetic variation and immunity acquired through repeated exposure [1, 3, 4]. During asymptomatic infection, continued parasite exposure provides a setting in which to examine how circulating monocytes regulate innate recognition, inflammation and antigen processing in the absence of acute febrile disease.

Through phagocytosis of parasitized erythrocytes, cytokine production and antigen presentation, circulating monocytes connect innate recognition of blood-stage parasites with the activation and regulation of lymphocyte responses [5, 6]. Classical, intermediate and nonclassical subsets differ in CD14 and CD16 expression, phagocytic capacity and inflammatory and antigen-presenting properties. Infection-associated changes in these functions can arise within a subset as well as through redistribution of the circulating populations.

Exposure-dependent changes in monocyte function occur even at subpatent parasite densities. Loughland et al. documented sustained monocyte activation and transcriptional responses below the densities usually associated with clinical disease [7]. Experimental studies have identified both attenuated inflammatory responses after repeated parasite exposure [8] and enhanced responses to subsequent Toll-like receptor stimulation after parasite-associated priming [9]. Exposure history, cellular differentiation and the nature of the subsequent stimulus therefore shape the direction of myeloid adaptation.

At the interface between innate recognition and adaptive immunity, human leukocyte antigen (HLA) class II antigen presentation requires coordinated expression of peptide-loading and peptide-presenting molecules. HLA-DM facilitates peptide exchange and editing, while the class II transactivator CIITA and regulatory factor X (RFX) complex coordinate transcription of HLA class II genes [10, 11, 12]. The biosynthetic demands of immune-cell activation also depend on metabolic substrates, including guanine nucleotides required for RNA synthesis and intracellular signaling. IMP dehydrogenases catalyze a committed step in de novo guanine-nucleotide synthesis [13], placing nucleotide metabolism among the processes relevant to myeloid activation. The regulation of metabolic and immune effector genes is therefore a complementary aspect of the transcriptional response to parasite exposure [14].

The sympatric Fulani and Mossi populations in Burkina Faso differ in reported malaria susceptibility and immune responses despite overlapping endemic settings [15]. Shahin et al. identified both within-population infection associations and interpopulation transcriptional variation in single-cell profiles from children, together with population-specific genetic regulatory effects in monocytes [15]. In a separate study of CD14-enriched monocytes from Fulani males aged 15–24 years, Quin et al. described infection-associated differences in translation, ribosome biogenesis and chromatin-related expression [16]. These studies establish population and cellular context as important dimensions of malaria-associated transcription. Comparing infection effects across populations and between monocyte subsets can resolve the shared and subset-dependent components of these responses.

We asked whether asymptomatic *P. falciparum* infection is associated with concordant transcriptional responses across Fulani and Mossi children, and which components differ between CD14 and CD16 monocytes. We reanalyzed the single-cell cohort of Shahin et al. [15] using participant-level pseudobulk profiles [17, 18, 19]. An equally weighted mean of the two population-specific infection effects identified shared directions of association, while direct CD14–CD16 contrasts tested differences between subsets. Analyses of relative cell abundance, gene sets and regulator-target expression placed these associations in their cellular and molecular context. We compared the resulting gene signature with published expression programs [20] and evaluated its association with infection in independent paired whole-blood samples [21].

To examine related expression patterns across clinical states, we analyzed paired CD14-monocyte profiles during recovery from symptomatic malaria in the Sabah cohort of Dooley et al. [22] and evaluated monocyte-derived gene panels in whole blood from children with uncomplicated and severe malaria [23]. This design distinguishes transcription shared across populations from subset-dependent responses and tests how these findings extend across sampling times and blood compartments.

## Materials and methods

### Study populations and input data

The Fulani–Mossi cohort comprised demultiplexed peripheral-blood mononuclear-cell transcriptomes from 126 Fulani and Mossi children associated with GEO accessions GSE273781 and GSE273785 [15]. The cohort included 35 infected and 23 uninfected Fulani participants and 52 infected and 16 uninfected Mossi participants. Shahin et al. screened for infection using rapid diagnostic testing and confirmed it by microscopy and PCR; parasitemia was independently counted by two technicians from Giemsa-stained smears [15]. Asymptomatic infection was defined using an axillary-temperature threshold of 37.5 °C and absence of current fever or a history of fever during the preceding two days; antimalarial treatment was administered after blood collection [15].

The Fulani–Mossi expression data were obtained from the single-cell object distributed by Shahin et al. (*MoFu_unfiltered.RDS*), together with cell-type annotations, participant identifiers, age, library-pool assignments and batch metadata. Cell barcodes were linked to participant and library identifiers before quality control and annotation review. The Sabah cohort (GSE217930) comprised six participants sampled during symptomatic malaria and follow-up, together with two endemic controls sampled once [22]. The acute library GSM6730083 (Child1, day 0) was excluded because Dooley et al. reported a 10x Chromium wetting error; this participant’s follow-up libraries remained eligible. The clinical whole-blood cohort, GSE289197, comprised 79 samples classified as uncomplicated malaria (UM), cerebral malaria (CM), severe malarial anemia (SMA), or concurrent CM and SMA (CM + SMA) [23].

The independent asymptomatic whole-blood cohort, GSE230169, included 14 Ugandan children aged 2–12 years, each sampled during asymptomatic *P. falciparum* infection and an uninfected state, yielding 28 samples [21]. We used the deposited normalized expression matrix and participant-linked sample metadata.

#### Single-cell quality control and annotation

Raw RNA counts and metadata were processed separately for each cohort using established single-cell frameworks [24, 25, 26]. Cells required at least 200 detected features and 500 counts, with per-library filtering at three median absolute deviations for log10-transformed feature and count metrics. Mitochondrial filtering comprised an upper threshold of 20% and a three-deviation criterion, and libraries required at least 100 retained cells. Participant assignments from Shahin et al. were retained without further doublet detection, whereas putative doublets in the longitudinal cohort were identified using scDblFinder with an expected doublet rate of 6% [27].

After log normalization in Seurat, 3,000 variable features were selected and 40 principal components calculated; 30 dimensions were used for neighborhood and UMAP construction at a clustering resolution of 0.6 [28, 29]. Harmony correction was applied where usable batch or library covariates were available [30]. SingleR assignments [31] against MonacoImmuneData [32] were reviewed with marker expression and the original investigators’ cell-type annotations, with marker testing restricted to at most 5,000 cells per cluster. This reviewed cluster assignment defined the primary annotation used for lineage-specific analyses. Cells outside the selected clusters retained their original annotations for visualization. In the Fulani–Mossi cohort, CD14 monocytes encompassed classical-like and intermediate-like clusters, while the CD16 group corresponded to an *FCGR3A*-expressing cluster. Expression models used unintegrated RNA counts.

#### Participant-level expression models

Counts were aggregated by participant and cell type, with visit included as an additional grouping variable for the longitudinal cohort [17, 18, 19]. Pseudobulk profiles required at least 20 cells, and each population-by-infection group required at least three eligible participants. Low-expression genes were excluded with edgeR filterByExpr using minimum count 10 and minimum total count 15. Trimmed mean of M-values normalization, voom weighting, linear-model fitting and robust empirical-Bayes moderation were performed with edgeR and limma [33, 34]. The Fulani–Mossi design included four population-by-infection groups, continuous age, sex and batch, with batch labels treated as categorical values as recorded in the participant metadata.

The primary contrast was defined as the equally weighted mean of the infected-versus-uninfected logL fold changes in Fulani and Mossi children, 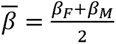. The gene-specific variances and covariance of these effect estimates were obtained from the weighted design matrix and moderated residual variance. The variance of the mean contrast was calculated as 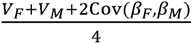, where *V*_F_ and *V*_M_ denote the variances of the Fulani and Mossi effect estimates, respectively.

Moderated t tests and pointwise 95% confidence intervals were calculated with the fitted degrees of freedom, followed by Benjamini–Hochberg adjustment across all tested genes within each lineage and contrast. We selected genes with infection effects in the same direction in both populations, an absolute mean logL fold change ≥ 0.25 and a Benjamini–Hochberg adjusted P < 0.05 for the equally weighted mean. Population-specific infection effects, population differences within infection strata and the Fulani-minus-Mossi infection interaction were estimated separately.

The influence of age adjustment was examined by refitting batch-and-sex-only models on the same gene universes, and the contribution of covariance was assessed by comparing full and covariance-zero variances while holding fitted effects constant. Gene-level effect estimates were compared with the corresponding within-population results from Shahin et al. [15], with the availability of reported effect estimates and adjusted *P* values documented separately (Supplementary Data 2).

### Direct comparison of CD14- and CD16-monocyte infection responses

We compared CD14 and CD16 profiles from participants with at least 20 cells in both subsets. Genes were filtered separately within each subset using the thresholds described above, and the intersection was retained. TMM normalization was performed separately by subset on this common gene set. Voom weights were estimated jointly using fixed participant intercepts and subset-specific population-by-infection group, age, sex and batch terms. Within-participant CD16-minus-CD14 logL-expression differences were fitted with precision weights equal to the inverse sum of the two profile variances, followed by robust empirical-Bayes moderation. The primary contrast averaged the Fulani and Mossi subset-by-infection interactions equally: (infected − uninfected in CD16) − (infected − uninfected in CD14). Benjamini–Hochberg correction covered all commonly expressed genes for this contrast, with FDR < 0.05 and no additional effect-size cutoff. Population-specific interactions and their difference were estimated separately (Supplementary Data 9).

#### Cell definition and influence analyses

To assess annotation sensitivity, CD16 counts were reaggregated using all cells classified as CD16 monocytes by Shahin et al. [15] and, separately, cells classified as CD16 under both annotations. Comparisons included all eligible participants, participants common to the compared definitions, and a fixed set of 103 participants and 7,822 genes from the primary CD16 analysis. Expression filtering followed each comparison’s specification, and normalization, voom weighting, model fitting and empirical-Bayes moderation were repeated. CD14-monocyte and NK-cell estimates were also compared across alternative cluster definitions using models adjusted for sex and batch (Supplementary Table S3).

The influence of individual participants and library pools on CD16 expression estimates was assessed through 103 leave-one-participant-out and 31 leave-one-pool-out refits. For participants represented in multiple pools, counts contributed by the omitted pool were subtracted while counts from the remaining pools were retained. The minimum requirement of 20 cells per pseudobulk profile was reapplied, with the primary tested gene set held fixed, and effect directions, absolute changes in effect estimates and gene-selection frequencies were recorded. Sensitivity to the single-participant batch category was assessed by repeating the CD16 expression analysis after excluding the sole eligible participant in one batch category (PAM573, batch 21) (Supplementary Data 3).

#### Relative cell composition

Relative lineage abundance was calculated for each of the 126 Fulani and Mossi participants using either the total number of cells assigned to the nine primary lineages or the total number of quality-controlled cells as the denominator, while the participant–lineage combinations with zero cells were retained. The empirical-logit response was 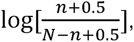, where n denotes lineage count and N the corresponding denominator. Four population-by-infection groups, age, sex and batch were included in the design, and five contrasts were evaluated across nine lineages. Benjamini–Hochberg correction was applied across all 45 tests within each denominator and model, with nine-lineage corrections within contrasts and group-only models evaluated as sensitivity analyses. Composition inference was confined to the Fulani–Mossi cohort, in which multiple lineages were retained under the primary annotation.

#### Gene-set and regulator-target expression analyses

Human Hallmark, Reactome and Gene Ontology biological-process sets were obtained through msigdbr 26.1.1, database version 2026.1.Hs [35, 36], and restricted to sets containing 10–500 represented genes. CAMERA was applied to participant-level voom expression, weights and the population-by-infection design, with residual intergene correlation estimated for the primary tests and fixed at 0.01 in a sensitivity analysis [33, 37]. Benjamini–Hochberg correction was applied across all eligible sets within each lineage, contrast and correlation specification. Preranked enrichment estimates [38], population-specific normalized enrichment scores and leading-edge memberships are provided alongside the correlation-adjusted results in Supplementary Data 5.

Signed regulator–target relationships were obtained from the CollecTRI version 2.0 network [39, 40, 41]. A regulon denotes the set of target genes assigned to a regulator in this network. Within each lineage, voom logL counts per million were centered and scaled to unit sample standard deviation for each gene across participants. For each regulon, the participant-level score was the mean standardized expression of at least five variable targets, weighted by the sign of the corresponding regulatory relationship. Higher values indicate greater expression in the direction assigned by the network. These summaries were analyzed with equal participant weights in the age-, sex- and batch-adjusted joint model, with robust empirical-Bayes moderation. Population-specific and equal-mean contrasts were evaluated directly, with Benjamini–Hochberg adjustment across all tested regulons within each lineage and contrast [42].

Target and participant dependence was examined for the 31 regulator–lineage pairs from the initial screen by omitting individual targets or participants and removing targets shared with other selected regulons in the same lineage. Gene scaling was held fixed for these descriptive influence analyses, and at least five remaining targets were required for shared-target comparisons. Residual score correlations and target overlap were quantified alongside changes in estimated effects.

### Comparison with published expression programs

We compared the 41-gene monocyte signature with modules M2 and M3 and the 214-gene infection signature reported by Duncombe et al. [20], using gene membership and direction from their supplementary tables. Here, M2 and M3 denote transcriptional modules. Within each monocyte subset, eligible profiles were expression-filtered and TMM-normalized, and logL counts per million (prior count 2) were centered and scaled by gene across participants. An expression score summarizes a gene set in one participant: for the 41- and 214-gene signatures, it was the mean standardized expression of genes increased with infection minus the mean for genes decreased with infection. A higher value therefore indicates greater expression in the signature’s infection-associated direction. Module summaries used signed means and required complete membership. For the 41- and 214-gene signatures, complete scores were primary endpoints; predefined secondary versions required at least 80% of each directional component. This common framework differs from the geometric means used for bulk modules by Duncombe et al.

Ordinary least-squares models included population-by-infection group, age, sex and categorical batch, with equal participant weights. We estimated the equal-population mean infection association, residual Pearson correlations after adjustment for the complete design, and the 41-gene association with M2 included as an additional covariate. These were within-cohort comparisons. Benjamini–Hochberg correction was applied separately within each association, correlation, conditional-association and overlap table. Gene overlap was tested by upper-tail hypergeometric tests on the common expressed background. Coverage of the T-cell-associated M1 module was recorded separately (Supplementary Table S10; Supplementary Data 9).

#### Paired longitudinal CD14-monocyte expression

Classical monocytes in the Sabah cohort were identified by matching library identifiers and cell barcodes to the celltype annotations deposited by Dooley et al. [22]. The local raw count matrix retained hemoglobin genes omitted from their original expression analysis. Counts were aggregated by participant and visit using three cell definitions: the reviewed CD14 annotation, Dooley et al.’s classical-monocyte annotation, and the union of clusters 7 and 15. Each paired comparison required at least three participants with at least 20 qualifying cells at both visits; endemic controls were excluded. Gene filtering, TMM normalization and voom weighting were performed separately for each contrast and cell definition, with participant included as a fixed effect. Differential expression required Benjamini–Hochberg-adjusted *P* < 0.05 across all tested genes and absolute logL fold change ≥ 0.25. The day-7 versus day-28 comparison was also repeated in the same three participants under all definitions to separate annotation effects from participant inclusion.

For the primary CD14 trajectories, expression was plotted as logL counts per million using TMM-adjusted library sizes across the six profiles from three paired participants (Supplementary Fig. S1). Hemoglobin RNA was quantified as the proportion of total unique molecular identifiers (UMIs) assigned to *HBA1*, *HBA2*, *HBB*, *HBD*, *HBG1* and *HBG2*. Erythroid-associated RNA was assessed separately through the proportion of cells expressing at least one UMI for *ALAS2*, *AHSP* or *GYPA* (Supplementary Data 6).

### Independent paired evaluation during asymptomatic infection

The 41-gene membership and effect directions were fixed before evaluation in GSE230169 [21]. Unambiguous gene assignments were retained, and deposited normalized expression was transformed as logL(expression + 1), then centered and scaled by gene across the 28 samples. We applied the increased-minus-decreased expression summary defined above. The complete signature was the primary endpoint; a predefined secondary version required at least 80% of each directional component, corresponding to at least 11 of 13 increased and 23 of 28 decreased genes. Within-participant asymptomatic-minus-uninfected differences were tested by a two-sided exact sign-flip test over all 16,384 sign assignments. Pointwise 95% confidence intervals and a secondary test used the paired t distribution with 13 degrees of freedom. Holm adjustment was applied across estimable endpoints within the score family (Supplementary Table S11; Supplementary Data 9).

### Monocyte-derived gene panels across clinical malaria syndromes

For clinical-severity comparisons in GSE289197, we retained the nine-gene CD16-monocyte panel defined in the initial analysis: *IMPDH1*, *PPM1N*, *ADPRH*, *SNED1*, *CHD1*, *MSR1*, *HLA-DMA*, *DCXR* and *WDR74*. All nine belong to the 41-gene signature and were evaluated across 79 whole-blood samples [23]. This clinical panel is distinct from the nine genes identified by the CD14–CD16 interaction analysis. Count-matrix columns were matched to sample metadata, and one feature with incomplete counts was excluded. The panel was evaluated under the original gene mapping and after restriction to features whose stable identifiers mapped unambiguously to a gene symbol. For each mapping, counts were summed by gene symbol, TMM-normalized, converted to logL counts per million (prior count 2), and standardized by gene across all 79 samples [34].

The clinical expression score contrasted the two genes increased in infected CD16 monocytes, *IMPDH1* and *PPM1N*, with the seven decreased genes: mean standardized expression of the former minus that of the latter. A post hoc 11-gene version added *CALHM6* and *H2AC25* to the decreased component after unique identifier mapping. Both panels therefore summarize the direction of the monocyte expression pattern in whole blood.

Associations with clinical syndrome were assessed using models adjusted for age, sex and sequencing platform (Illumina HiSeq 4000 or NovaSeq 6000). The original nine-gene analysis additionally included the syndrome-specific matching stratum recorded in GEO (*CM*, *SMA* or *CM* + *SMA*), which groups severe cases with their corresponding uncomplicated-malaria controls. After unique gene mapping, both panels were evaluated with the same demographic and platform covariates and either matching stratum or recorded ethnicity in separate models. Adjusted score differences were estimated for CM, SMA and concurrent CM and SMA relative to UM, together with the equally weighted mean of the three severe-syndrome differences. Benjamini–Hochberg adjustment covered the four contrasts within each panel and model, with additional adjustment across the eight panel-by-contrast tests for the two uniquely mapped panels within each covariate model [33].

### Software, gene nomenclature and research ethics

Analyses used R 4.5.2, Python and Snakemake [43], with version 2.0.1 of the main workflow and separate extensions for subset interactions, external expression summaries and published-program comparisons. Gene identifiers were reconciled with SYMBOL and ALIAS mappings in org.Hs.eg.db. We use *CALHM6*, *H2AC25* and *PLAAT4* for *FAM26F*, *HIST3H2A* and *RARRES3*, respectively [44, 45]; original identifiers and mapping classifications are retained in Supplementary Tables S8 and S9. Ambiguous aliases retain their original identifiers. Source code, software-session records, input identifiers, model matrices and machine-readable results accompany the supplementary files. All analyses used deidentified public datasets collected under the ethical approvals and consent procedures reported by the original investigators [15, 21, 22, 23].

## Results

### Cellular representation across the study cohorts

The Fulani–Mossi analysis included 111,290 quality-controlled cells from 126 children: 55,715 from Fulani and 55,575 from Mossi participants [15] (Table 1). The reviewed annotation retained 63,941 cells for lineage-specific analysis, including 8,235 CD14 and 8,526 CD16 monocytes. It agreed with Shahin et al.’s monocyte assignments for 8,063 of their 8,283 CD14 cells (97.3%) and 8,360 of their 8,528 CD16 cells (98.0%). The remaining 47,349 cells were retained in the atlas under the original investigators’ annotations; CD4 central-memory T cells, CD8 effector-memory T cells and intermediate B cells accounted for 31,615 of these cells (Fig. 1A,B). Participant retention is detailed in Supplementary Table S1 and Supplementary Data 1.

**Figure 1.**
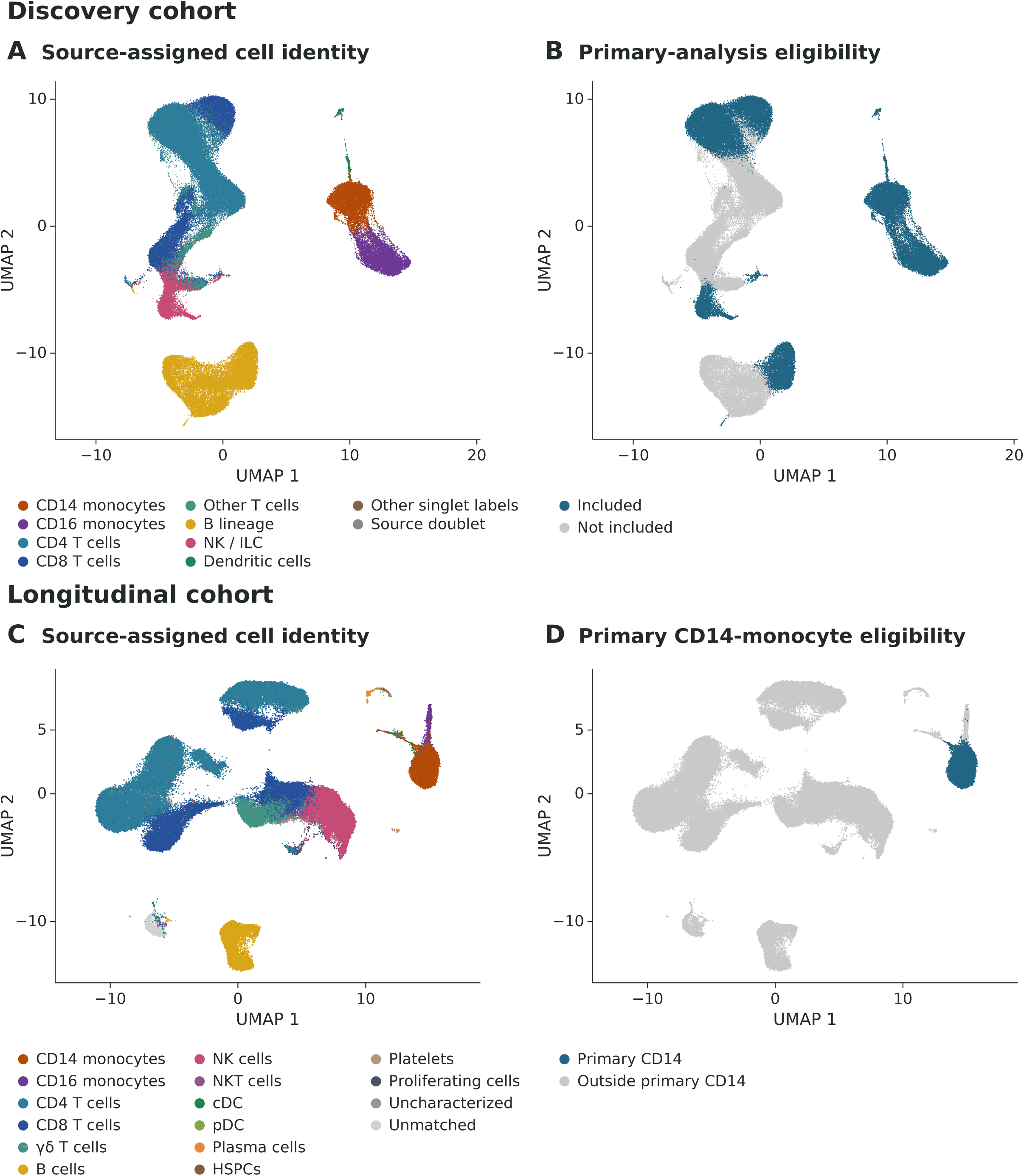
Cell identity and inclusion in the Fulani–Mossi and longitudinal analyses. (A,B) The same 111,290 Fulani–Mossi cells are colored by broad lineage from Shahin et al.’s annotations (A) or by inclusion in the primary analysis (B; 63,941 cells included). (C,D) The same 96,677 cells from 19 Sabah libraries are colored by Dooley et al.’s annotations after within-library barcode matching (C) or by inclusion in the primary CD14 population (D; 5,497 cells included). Unmatched denotes a cell without a barcode match in the corresponding source library; uncharacterized is a label in Dooley et al.’s annotations. Each point represents one cell. Coordinates are shared within each cohort, not between cohorts. The Sabah panels include endemic controls and exclude the failed acute library.

**Table 1.** Cohort representation and analytical populations.

| **Cohort or group** | **N** | **QC cells** | **Primary cells** | **Participants eligible for CD16 analysis, n** |
|---|---|---|---|---|
| Fulani uninfected | 23 | 20,080 | 11,287 | 17 |
| Fulani infected | 35 | 35,635 | 21,492 | 29 |
| Mossi uninfected | 16 | 16,424 | 9,200 | 13 |
| Mossi infected | 52 | 39,151 | 21,962 | 44 |
| Discovery total | 126 | 111,290 | 63,941 | 103 |
| Longitudinal | 8 | 96,677 | 5,497 | Not applicable |
| Clinical whole blood | 79 | Not applicable | Not applicable | Not applicable |
| Paired asymptomatic whole blood | 14 | Not applicable | Not applicable | Not applicable |

N denotes participants in the single-cell and paired asymptomatic cohorts and samples in the clinical whole-blood cohort. QC denotes quality-controlled cells. Primary cells are those retained under the reviewed annotation for lineage-specific analyses. The Fulani–Mossi cohort included asymptomatic infected and uninfected children; 94 had eligible CD14 and CD16 profiles for direct subset comparison. The longitudinal counts exclude the failed Child1 day-0 library and include six cases and two endemic controls. Three cases contributed paired day-7/day-28 profiles under the primary CD14 definition and five under the classical-monocyte annotation of Dooley et al. Clinical whole-blood groups were UM (28), *CM* (21), *SMA* (20) and concurrent *CM* + *SMA* (10). The independent asymptomatic cohort contributed 28 samples from 14 paired participants. Supplementary Data 1 and 9 give participant retention and metadata.

The Fulani–Mossi cohort contributed 658 eligible pseudobulk profiles across cell types. CD16 analyses included 103 children (17 uninfected and 29 infected Fulani; 13 uninfected and 44 infected Mossi) and 7,822 genes; CD14 analyses included 112 children and 7,038 genes. The Sabah cohort contributed 96,677 quality-controlled cells across 19 libraries, of which 5,497 were assigned to the primary CD14 group, including 2,972 cells from the two endemic controls. Of 5,508 classical monocytes identified by barcode matching to Dooley et al.’s annotations, 5,335 (96.9%) also belonged to the reviewed CD14 group (Fig. 1C,D).

### Concordant infection-associated transcription in CD16 monocytes

The equal-population analysis identified 41 CD16-monocyte genes and *CRTC3* in naive B cells with FDR < 0.05, absolute mean logL fold change ≥ 0.25 and concordant infection effects in Fulani and Mossi children (Table 2; Fig. 2; Supplementary Table S2). In CD16 monocytes, 13 genes had higher and 28 had lower expression in infected children. Mean logL fold changes were 0.304 for *IMPDH1* (95% CI 0.186 to 0.423), 0.580 for *PPM1N* (0.356 to 0.804), −1.172 for *PRDM1* (−1.608 to −0.736), −0.551 for *HLA-DMA* (−0.791 to −0.312) and −1.148 for *MSR1* (−1.707 to −0.589). Increased *S100A8* and *S100A9* expression accompanied reductions in *HLA-DPB1*, *HLA-DRA* and *HLA-DRB1*, connecting inflammatory and antigen-presentation components of the response.

**Figure 2.**
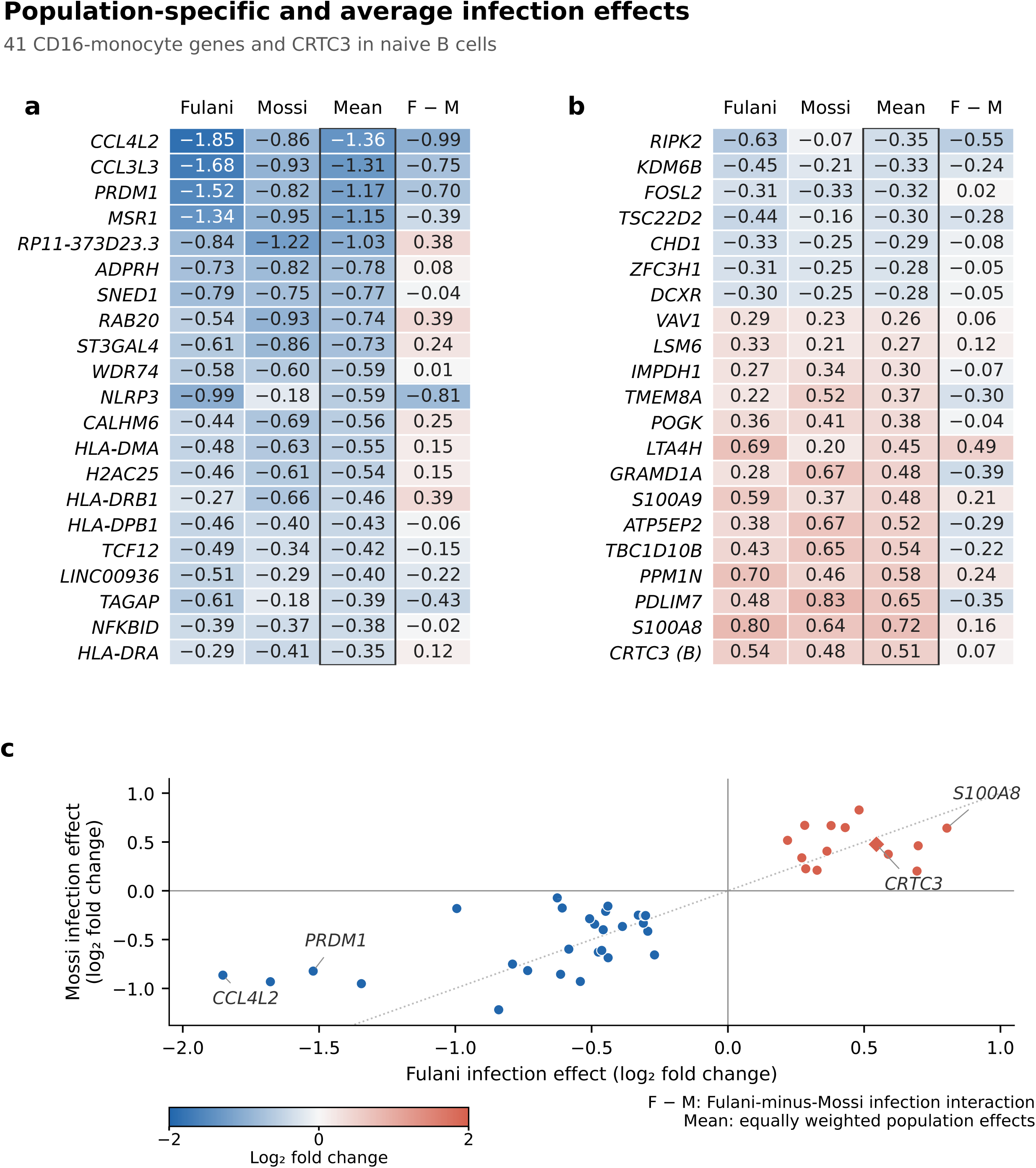
Infection-associated expression across Fulani and Mossi children. Panels a and b show log□ fold changes for all 42 selected genes: 41 CD16-monocyte genes ordered by the equally weighted mean infection effect, followed by *CRTC3* in naive B cells. Columns show the Fulani, Mossi, equal-population mean and Fulani-minus-Mossi interaction contrasts. Colors and numbers encode the same estimates; the outlined mean column denotes the selection contrast. Panel c compares population-specific estimates; circles denote CD16-monocyte genes and the diamond denotes *CRTC3*. Blue and red indicate negative and positive mean effects, respectively, and the dotted line denotes equal estimated effects. Models were adjusted for age, sex and batch. Selection required mean-contrast FDR < 0.05, absolute mean log□ fold change ≥ 0.25 and concordant population-specific directions; population-specific FDR values were ≥ 0.05. Pointwise 95% confidence intervals for all contrasts appear in Supplementary Fig. S3 and the numerical source data.

**Table 2.** Population-averaged differences in expression by infection status.

| **Lineage** | **Gene** | **Mean log□ FC** | **95% CI** | **Adjusted P** |
|---|---|---|---|---|
| CD16 | *IMPDH1* | 0.304 | 0.186 to 0.423 | 0.0029 |
| CD16 | *PPM1N* | 0.580 | 0.356 to 0.804 | 0.0029 |
| CD16 | *PRDM1* | −1.172 | −1.608 to −0.736 | 0.0029 |
| CD16 | *SNED1* | −0.771 | −1.069 to −0.472 | 0.0029 |
| CD16 | *CHD1* | −0.289 | −0.406 to −0.172 | 0.0042 |
| CD16 | *ADPRH* | −0.776 | −1.104 to −0.448 | 0.0088 |
| CD16 | *HLA-DMA* | −0.551 | −0.791 to −0.312 | 0.0126 |
| CD16 | *CALHM6* | −0.563 | −0.820 to −0.305 | 0.0172 |
| CD16 | *KDM6B* | −0.329 | −0.479 to −0.180 | 0.0172 |
| CD16 | *NLRP3* | −0.588 | −0.857 to −0.319 | 0.0172 |
| CD16 | *PDLIM7* | 0.655 | 0.351 to 0.958 | 0.0172 |
| CD16 | *WDR74* | −0.591 | −0.866 to −0.316 | 0.0172 |
| CD16 | *DCXR* | −0.278 | −0.410 to −0.146 | 0.0206 |
| CD16 | *H2AC25* | −0.537 | −0.794 to −0.279 | 0.0207 |
| CD16 | *CCL3L3* | −1.305 | −1.933 to −0.677 | 0.0221 |
| CD16 | *MSR1* | −1.148 | −1.707 to −0.589 | 0.0231 |
| CD16 | *S100A9* | 0.482 | 0.248 to 0.715 | 0.0231 |
| CD16 | *TMEM8A* | 0.368 | 0.189 to 0.547 | 0.0231 |
| CD16 | *NFKBID* | −0.376 | −0.562 to −0.191 | 0.0249 |
| CD16 | *VAV1* | 0.256 | 0.127 to 0.385 | 0.0322 |
| CD16 | *RAB20* | −0.735 | −1.109 to −0.362 | 0.0332 |
| CD16 | *GRAMD1A* | 0.476 | 0.232 to 0.720 | 0.0345 |
| CD16 | *HLA-DPB1* | −0.428 | −0.647 to −0.209 | 0.0345 |
| CD16 | *S100A8* | 0.723 | 0.354 to 1.092 | 0.0345 |
| CD16 | *CCL4L2* | −1.359 | −2.063 to −0.654 | 0.0350 |
| CD16 | *RIPK2* | −0.349 | −0.530 to −0.169 | 0.0350 |
| CD16 | *TBC1D10B* | 0.539 | 0.260 to 0.818 | 0.0350 |
| CD16 | *LINC00936* | −0.397 | −0.603 to −0.190 | 0.0354 |
| CD16 | *TCF12* | −0.415 | −0.633 to −0.197 | 0.0368 |
| CD16 | *HLA-DRA* | −0.354 | −0.541 to −0.168 | 0.0370 |
| CD16 | *ST3GAL4* | −0.735 | −1.123 to −0.346 | 0.0370 |
| CD16 | *TSC22D2* | −0.299 | −0.457 to −0.140 | 0.0376 |
| CD16 | *ATP5EP2* | 0.524 | 0.245 to 0.802 | 0.0385 |
| CD16 | *RP11-373D23.3* | −1.030 | −1.578 to −0.482 | 0.0385 |
| CD16 | *FOSL2* | −0.321 | −0.493 to −0.149 | 0.0397 |
| CD16 | *HLA-DRB1* | −0.463 | −0.710 to −0.216 | 0.0397 |
| CD16 | *LSM6* | 0.269 | 0.124 to 0.414 | 0.0417 |
| CD16 | *ZFC3H1* | −0.281 | −0.432 to −0.129 | 0.0417 |
| CD16 | *TAGAP* | −0.392 | −0.605 to −0.179 | 0.0435 |
| CD16 | *LTA4H* | 0.448 | 0.204 to 0.692 | 0.0461 |
| CD16 | *POGK* | 0.385 | 0.174 to 0.595 | 0.0465 |
| Naive B | *CRTC3* | 0.510 | 0.300 to 0.720 | 0.0194 |

The mean assigns equal weight to Fulani and Mossi infection effects, with age, sex and batch adjustment and full coefficient covariance. Selection required FDR < 0.05, absolute mean log□ fold change ≥ 0.25 and concordant signs. Confidence intervals are pointwise. Adjusted P values refer to the complete tested family within lineage and contrast. *CALHM6* and *H2AC25* were originally *FAM26F* and *HIST3H2A*. Population and interaction estimates are in Fig. 2 and Supplementary Data 2.

Before effect-size and directional filtering, 76 CD16 genes had FDR < 0.05 for the equal-population contrast. None of the 42 selected genes was significant in either population-specific analysis, and no CD16 population-by-infection interaction had FDR < 0.05. No CD14 gene satisfied the combined selection criteria. Age adjustment retained all 19 genes from the batch- and sex-adjusted analysis and identified 23 additional CD16 genes.

Across CD16 genes, the median model-based correlation between the estimated Fulani and Mossi infection effects was −0.0351. Incorporating their covariance reduced gene-wise standard errors by a median of 1.75%, yielding 41 selected CD16 genes compared with 37 when covariance was set to zero; *CRTC3* remained selected under both calculations (Supplementary Data 2).

For comparison with the original analysis of this cohort, Shahin et al. reported effect estimates for 66 of the 84 gene-by-population combinations represented by the 42 selected genes. All 66 agreed in direction with our estimates. Of 55 comparisons with reported adjusted P values, four were significant in their analysis: *PPM1N* in Fulani and *IMPDH1*, *CALHM6* and *HLA-DRB1* in Mossi children (Supplementary Table S8; Supplementary Data 8).

### CD16 associations remain directionally stable across annotations and sampling analyses

All 41 CD16 genes remained selected when counts were reaggregated using Shahin et al.’s CD16 annotation, which comprised 8,528 cells and yielded 104 eligible participant profiles. Mean infection effects were closely correlated with those from the reviewed annotation (r = 0.9903). Restricting counts to cells assigned a CD16 identity by both annotations retained 39 genes, with *TCF12* and *VAV1* falling below the combined criteria. Using Shahin et al.’s labels while holding participants and tested genes constant also retained 39 genes, with *HLA-DRB1* and *TCF12* falling below those criteria. Population-specific effect directions were unchanged for all 41 genes across these comparisons (Supplementary Table S3; Supplementary Fig. S2). Across 103 participant-deletion and 31 library-pool-deletion refits, the mean infection-effect direction was unchanged for every CD16 signature gene. Individual genes satisfied the selection criteria in 54–134 refits (median, 121); *ADPRH*, *CHD1*, *HLA-DMA*, *IMPDH1*, *PPM1N*, *PRDM1* and *SNED1* were retained in all 134. The only population-specific sign change involved *RIPK2*, whose Mossi estimate crossed zero after removal of one library pool. Excluding the sole participant in batch category 21 retained 40 of 41 genes, with *TAGAP* falling below the combined criteria (Supplementary Data 3).

### Infection responses differ between monocyte subsets

Ninety-four children had eligible profiles for both subsets, providing 188 profiles and 6,878 commonly expressed genes. Nine genes had significant interactions at FDR < 0.05 for the equal-population subset-by-infection interaction: *HLA-DQA2*, *CALHM6*, *PLAAT4*, *IFI27*, *RPS16*, *RPS14*, *HLA-DPB1*, *RPL27A* and *CD74* (Fig. 3A; Supplementary Table S9). Eight interactions were negative, indicating a more negative infection effect in CD16 than CD14 monocytes, whereas *IFI27* had a positive interaction. All nine interaction directions agreed between the population-specific estimates. Among 38 eligible members of the 41-gene signature, *CALHM6* and *HLA-DPB1* showed significant subset differences, with differences of −0.635 logL-fold-change units (95% CI −0.884 to −0.387; adjusted P = 0.00742) and −0.422 (−0.612 to −0.232; adjusted P = 0.03165), respectively.

**Figure 3.**
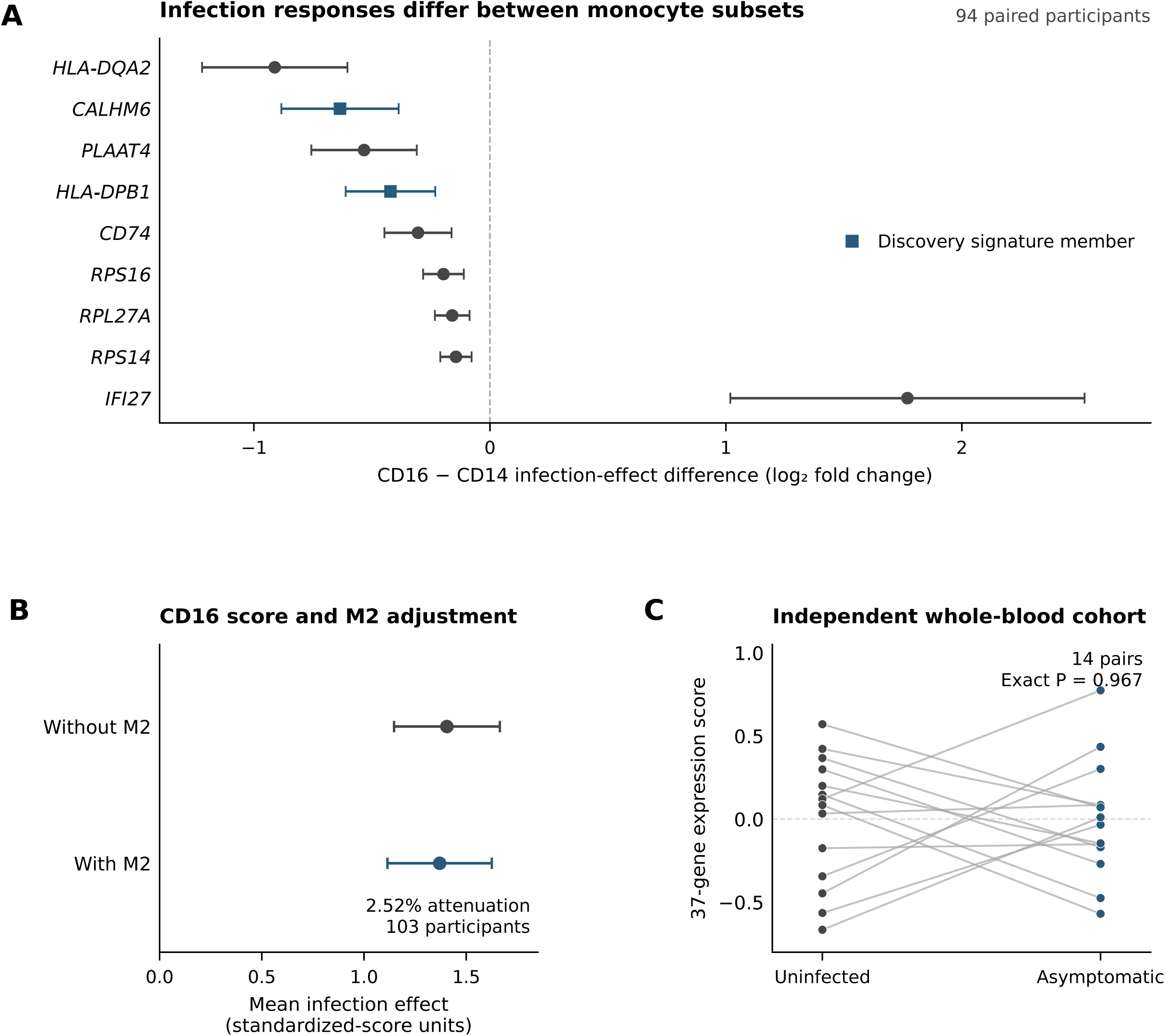
Monocyte-subset differences, M2-adjusted associations and independent whole-blood evaluation. (A) Equal-population mean differences between the CD16 and CD14 infection effects for the nine genes meeting Benjamini–Hochberg FDR < 0.05 among 6,878 tested genes in 94 participants with both subsets. The contrast is (infected − uninfected in CD16) − (infected − uninfected in CD14), averaged equally across Fulani and Mossi children. Models were adjusted for age, sex and batch. Points show estimates and whiskers show pointwise 95% confidence intervals. Blue squares identify members of the 41-gene monocyte signature; *CALHM6* was recorded as *FAM26F* in the deposited expression data. *PLAAT4* was recorded as *RARRES3* in the deposited expression data. (B) Equal-population mean infection association of the complete 41-gene CD16 score before and after inclusion of the complete ten-gene M2 score in 103 Fulani and Mossi participants. Both models include age, sex and batch; points and whiskers show estimates and pointwise 95% confidence intervals. M2 adjustment attenuated the estimated association by 2.52%. (C) The predefined 37-gene secondary score in 14 participants with paired uninfected and asymptomatic whole-blood samples from GSE230169. Each line connects samples from one participant; the two-sided exact sign-flip P value is shown. The mean paired difference was −0.00711 standardized-score units (paired-t 95% confidence interval −0.33793 to 0.32371). Score units in panels B and C are standardized separately within their respective cohorts and are not directly comparable.

### Shared monocyte expression and its relationship to the M2 module

In CD14 monocytes, 39 of the 41 signature genes passed expression filtering; *SNED1* and *ST3GAL4* were excluded. Their aggregate expression was associated with infection across 112 participants (equal-population difference, 0.369 standardized-score units; 95% CI 0.124 to 0.614; adjusted P = 0.00435). Both population-specific estimates were positive, with a significant adjusted association in Fulani children (Supplementary Table S10; Supplementary Data 9). Thus, the CD16-derived pattern included a shared monocyte component alongside the nine gene-specific subset differences.

All 41 signature genes and all ten members of the published M2 module were represented in 103 CD16 profiles. Their participant-level expression summaries were modestly correlated (raw r = 0.202; covariate-adjusted r = 0.227, adjusted P = 0.0403). Including M2 in the model changed the 41-gene mean infection association from 1.405 standardized-score units (95% CI 1.147 to 1.664) to 1.370 (1.115 to 1.625), a 2.52% reduction (Fig. 3B). M2 itself was not significantly associated with infection in this analysis (mean difference, 0.116; 95% CI −0.076 to 0.307; adjusted P = 0.281).

Within the common background of 6,604 expressed genes, the 41-gene signature shared no members with M2 or M3 and only *PPM1N* with the 214-gene comparator (overlap P = 0.524). Expression coverage was insufficient for complete M3 or CD14 M2 summaries and for either the complete or predefined reduced 214-gene comparator. Only one of nine M1 genes passed filtering in CD14 monocytes and two in CD16 monocytes. These endpoints were not estimated; retained and excluded members are listed in Supplementary Table S10 and Supplementary Data 9.

### No significant differences in relative lineage abundance after adjustment

After adjustment for age, sex and batch, none of the 45 lineage-by-contrast tests was significant at FDR < 0.05 under either denominator definition, with minimum adjusted *P* values of 0.328 for primary annotated cells and 0.231 for all quality-controlled cells (Fig. 4; Supplementary Table S4). In the group-only analysis, CD14-monocyte proportions differed between infected Fulani and Mossi participants when all quality-controlled cells were included in the denominator (adjusted *P* = 0.0343), but the association was no longer significant after covariate adjustment.

**Figure 4.**
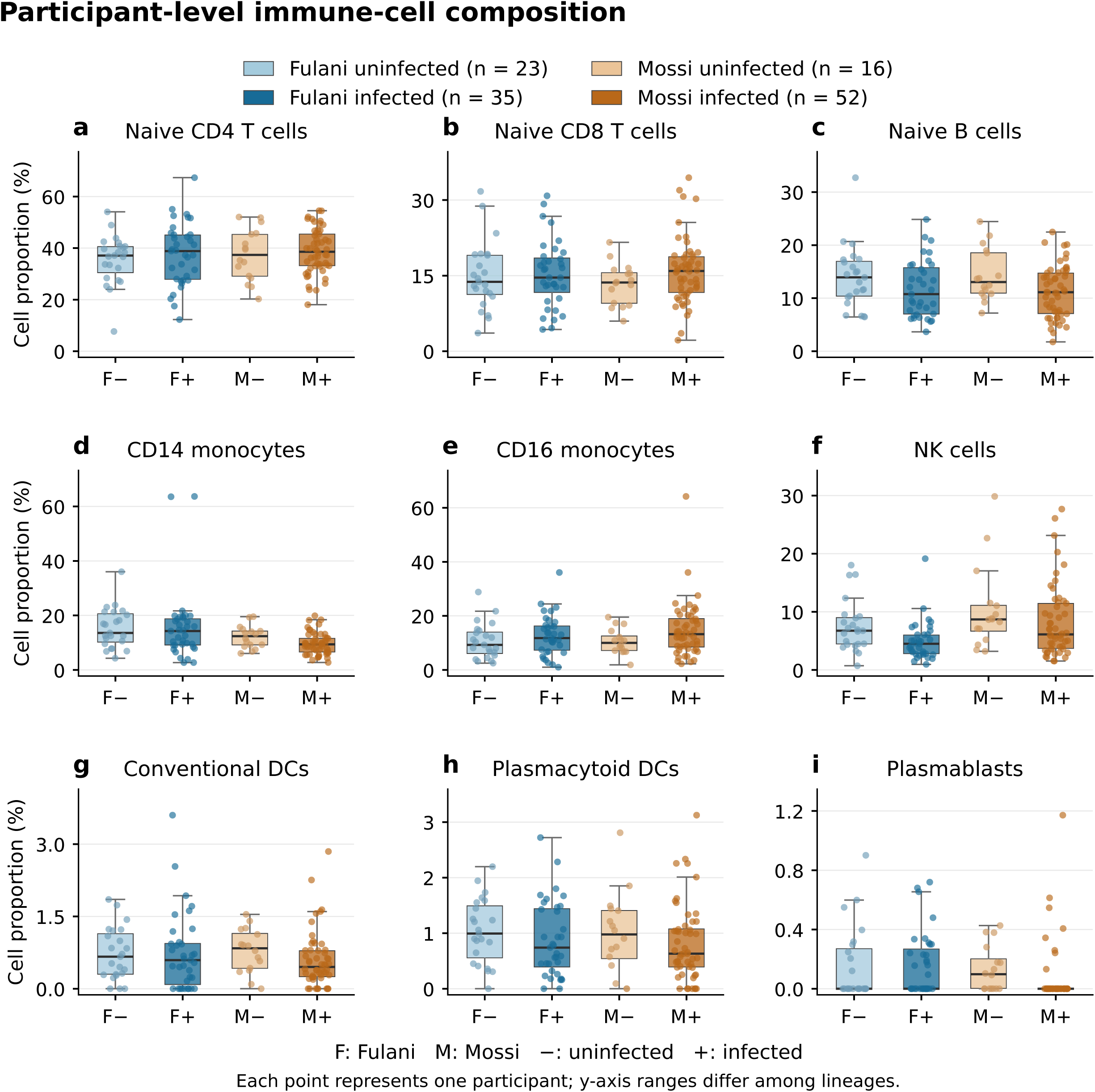
Distribution of immune-cell proportions by population and infection status. Panels a–i show observed percentages of primary annotated cells assigned to each lineage for all 126 Fulani and Mossi participants: 23 uninfected and 35 infected Fulani children, and 16 uninfected and 52 infected Mossi children. Each point represents one participant, including participants with zero cells of a lineage. Boxes indicate the median and interquartile range; whiskers extend to the most extreme observed value within 1.5 interquartile ranges of the box. The denominator is the total primary annotated cells for the participant, and y-axis ranges differ among lineages. In the age-, sex- and batch-adjusted composition analysis, all 45 lineage–contrast tests had FDR ≥ 0.05 under both primary and all-QC denominators; complete estimates and confidence intervals are reported in Supplementary Table S4, Supplementary Fig. S4 and Supplementary Data 4.

### Gene-set enrichment depends on intergene correlation

Across the six analyzed lineages, no gene set was significant at FDR < 0.05 in the primary CAMERA tests for the Fulani, Mossi, equal-population or population-by-infection interaction contrasts; among the 4,536 sets tested for the CD16 mean infection contrast, the minimum adjusted *P* value was 0.489. When intergene correlation was fixed at 0.01, 56 CD16 gene sets were significant at FDR < 0.05, with a median estimated residual correlation of 0.113 among these sets (Supplementary Table S5; Supplementary Data 5).

### RFX-associated target expression accompanies lower HLA transcription

Seventeen of 497 CD16 regulons were associated with infection in the equal-population analysis: 13 showed lower and four showed higher signed target-gene expression at FDR < 0.05 (Fig. 5). All 17 had concordant effect directions across populations, although none was significant within either population separately. No regulon was significant for the mean infection contrast in another lineage. Six associations from the initial screen were retained in the participant-level analysis: REL, RELB, RFXANK, RFXAP, RFX5 and MAX in CD16 monocytes.

**Figure 5.**
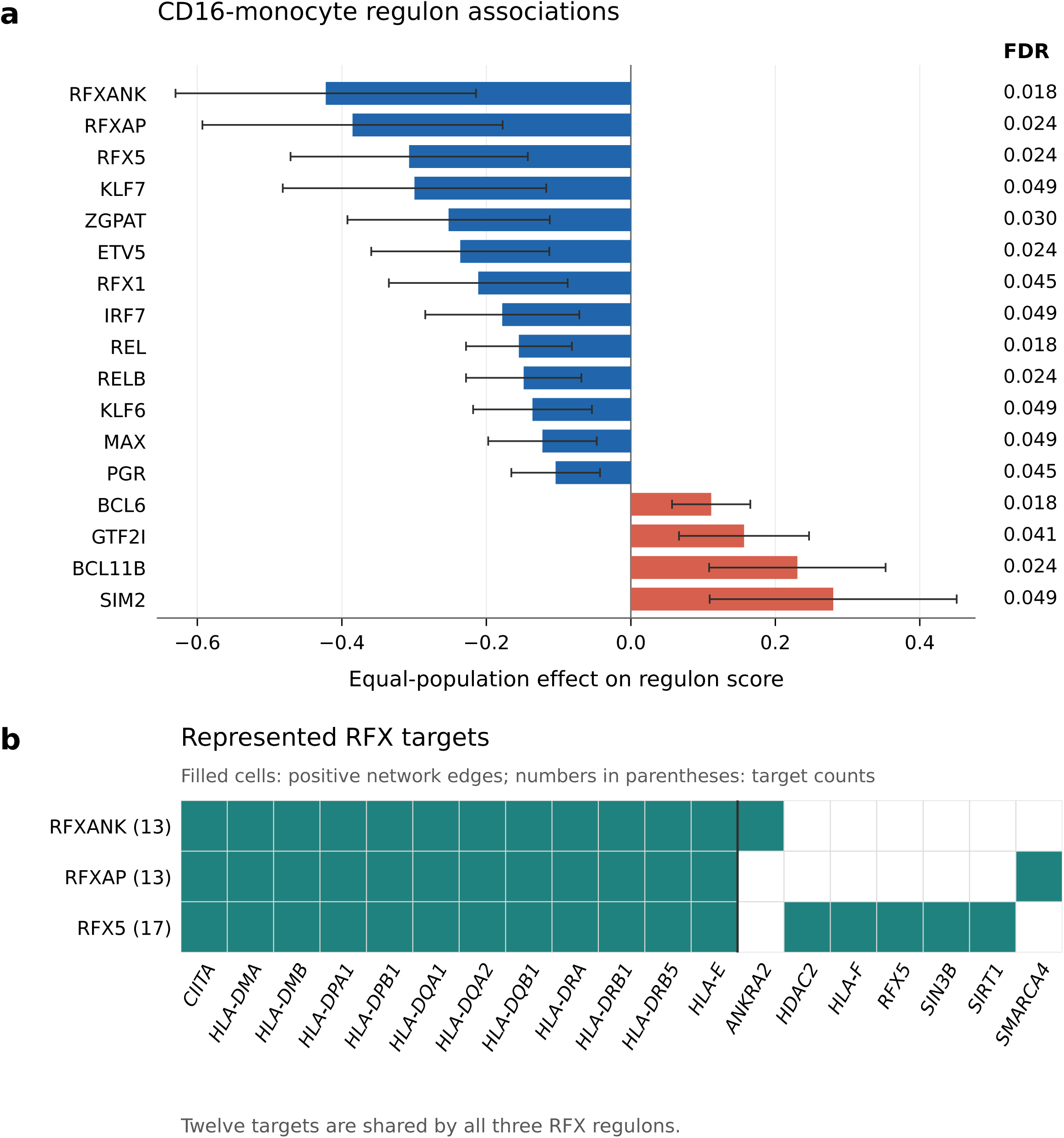
Regulon-associated expression and shared antigen-presentation targets in CD16 monocytes. (a) Diverging bars show the equal-population mean effects for the 17 regulon scores meeting FDR < 0.05 among 497 tested scores. Whiskers represent pointwise 95% confidence intervals; numbers at the right are adjusted P values. Negative and positive effects denote lower and higher signed target-gene expression during infection, respectively. Scores were fitted in 103 participants with adjustment for age, sex and batch, and coefficient covariance was included in the mean contrast. (b) Filled cells identify represented positive CollecTRI edges for RFXANK, RFXAP and RFX5; target counts are shown in parentheses. The first 12 targets are common to all three regulons, with remaining targets separated by the vertical rule. Scores represent signed expression of CollecTRI targets. Supplementary Fig. S5 shows population-specific estimates and pointwise 95% confidence intervals.

For these six regulons, the mean-effect direction was unchanged after omission of each target and in all 102 estimable participant-deletion refits. Each had fewer than five targets remaining after removal of genes shared with other selected CD16 regulons. RFXANK and RFXAP shared 12 of 13 represented targets, including multiple HLA class II genes, and the covariate-adjusted correlation between their regulon scores was 0.978 (Supplementary Table S5; Supplementary Data 5). The RFX associations therefore reflected strongly overlapping antigen-presentation transcripts.

### Classical-monocyte transcription changes during convalescence

Three of the six Sabah cases had at least 20 cells assigned to the reviewed CD14 group at both day 7 and day 28 and therefore qualified for the primary paired comparison. Six of 7,213 tested genes were differentially expressed: *TNFSF15*, *EGR2*, *HBA1*, *MT2A*, *IER2* and *Z93241.1* (Supplementary Fig. S1). All six retained their direction and significance when the same participants were analyzed using Dooley et al.’s classical-monocyte annotation. Applying that annotation to all cases added two eligible participants, producing five pairs. In this larger paired comparison, *TNFSF15* was lower at day 7 than day 28 (logL fold change −2.31, adjusted *P* = 0.0441), whereas *HBA1* (+2.87, adjusted *P* = 0.0215) and *MT2A* (+1.49, adjusted *P* = 0.0215) were higher. *EGR2*, *IER2* and *Z93241.1* remained directionally concordant but were not significant among the 6,058 tested genes (Supplementary Table S6; Supplementary Data 6). Hemoglobin transcripts accounted for 0.003–2.10% of UMIs in the six primary profiles, and erythroid-marker detection ranged from 0 to 7.04% of cells. Combining the primary CD14 cluster with cluster 15, which was predominantly classified as CD16 by Dooley et al., yielded no selected genes in either the original three pairs or all five pairs eligible under the combined definition. The latter group differed by one participant from the five pairs defined by Dooley et al.’s classical-monocyte labels. Under those classical-monocyte labels, the day-0 versus day-7 comparison included three pairs and identified no differentially expressed genes among 3,737 tested; only two pairs qualified for day 0 versus day 28, below the minimum of three required for model fitting.

### No detectable paired whole-blood association for the reduced signature

The independent asymptomatic cohort provided usable expression for 37 of 41 signature genes: 12 increased and 25 decreased members. This satisfied the predefined secondary coverage rule; four genes lacked usable expression for the complete endpoint (Supplementary Table S11). Across 14 participants, the mean asymptomatic-minus-uninfected difference was −0.00711 standardized-score units (95% CI −0.33793 to 0.32371; exact P = 0.96680; Holm-adjusted P = 0.96680). Seven participants had positive and seven had negative paired differences (Fig. 3C), with a consistent paired-t result (P = 0.96367).

### Monocyte-derived panels show no significant association with severe malaria syndromes

The clinical cohort comprised 28 samples from children with UM, 21 with CM, 20 with SMA and ten with concurrent CM + SMA. For the original nine-gene panel, the largest estimated difference was a lower expression score in SMA relative to UM (−0.690 standardized-score units; 95% CI −1.283 to −0.096; nominal *P* = 0.0234; four-contrast adjusted *P* = 0.0664). The equal-weight mean across the three severe syndromes was −0.376 (adjusted *P* = 0.0664), and the concurrent CM + SMA estimate was close to zero. None of the four associations was significant after multiple-testing adjustment (Table 3; Fig. 6).

**Figure 6.**
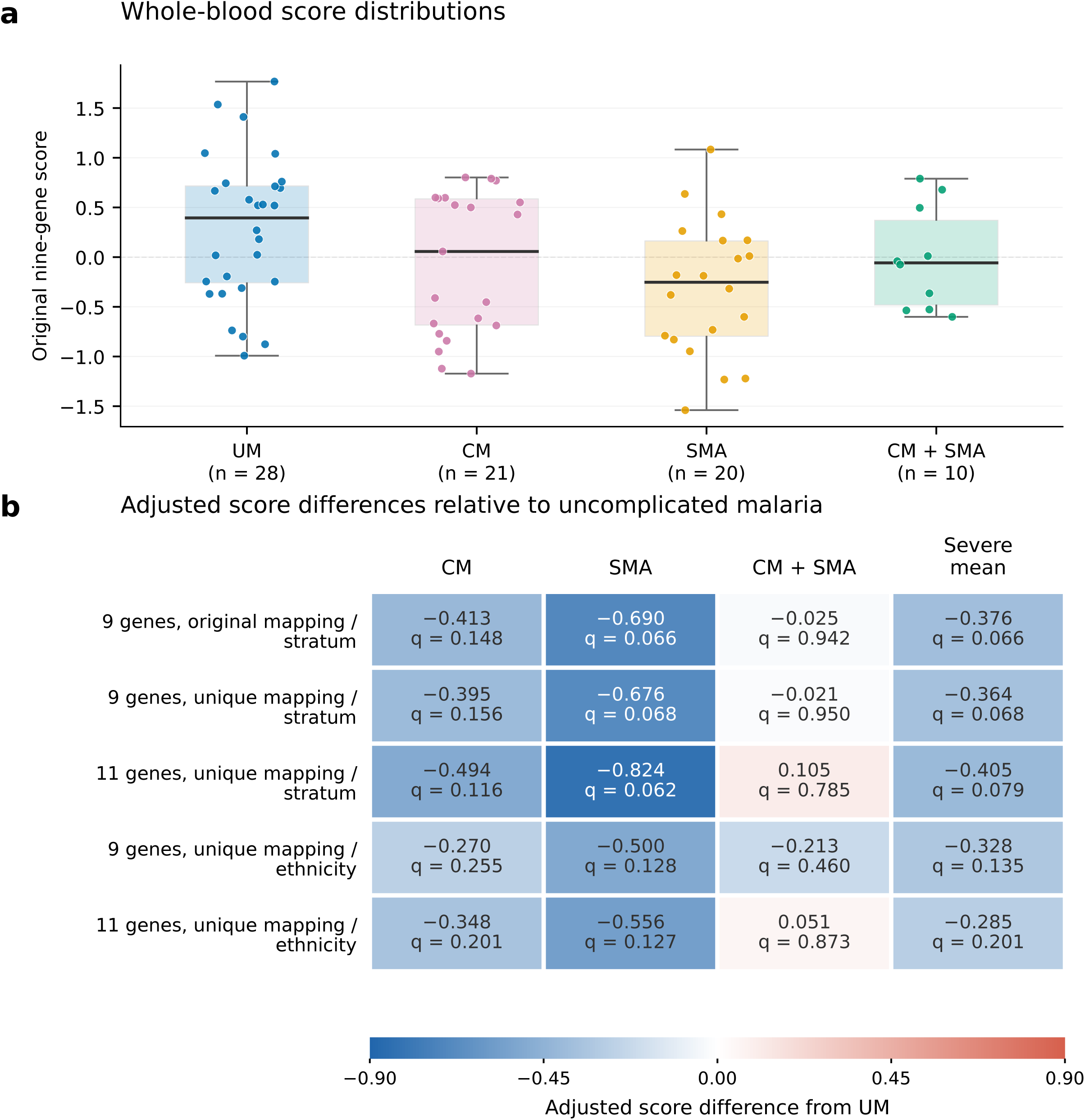
Whole-blood monocyte-derived scores by clinical malaria syndrome. (a) Each point represents the expression score for the nine-gene clinical panel (defined in Methods) under the original mapping for one sample: uncomplicated malaria (UM, n = 28), cerebral malaria (CM, n = 21), severe malarial anemia (SMA, n = 20) or concurrent CM + SMA (n = 10). Boxes show the median and interquartile range; whiskers extend to observations within 1.5 interquartile ranges. Distributions are unadjusted. (b) Cell color and the first number show the adjusted difference from UM; the second number gives the four-contrast Benjamini–Hochberg adjusted P value. Rows show the original nine-gene score with adjustment for matching stratum and the nine- and post hoc 11-gene scores after unique mapping, each with adjustment for either matching stratum or recorded ethnicity. Unique mapping retains features assigned unambiguously to a gene symbol. All models include age, sex and platform. The severe mean gives equal weight to CM, SMA and CM + SMA. No contrast met FDR < 0.05. Supplementary Fig. S6 gives pointwise 95% confidence intervals.

**Table 3.**
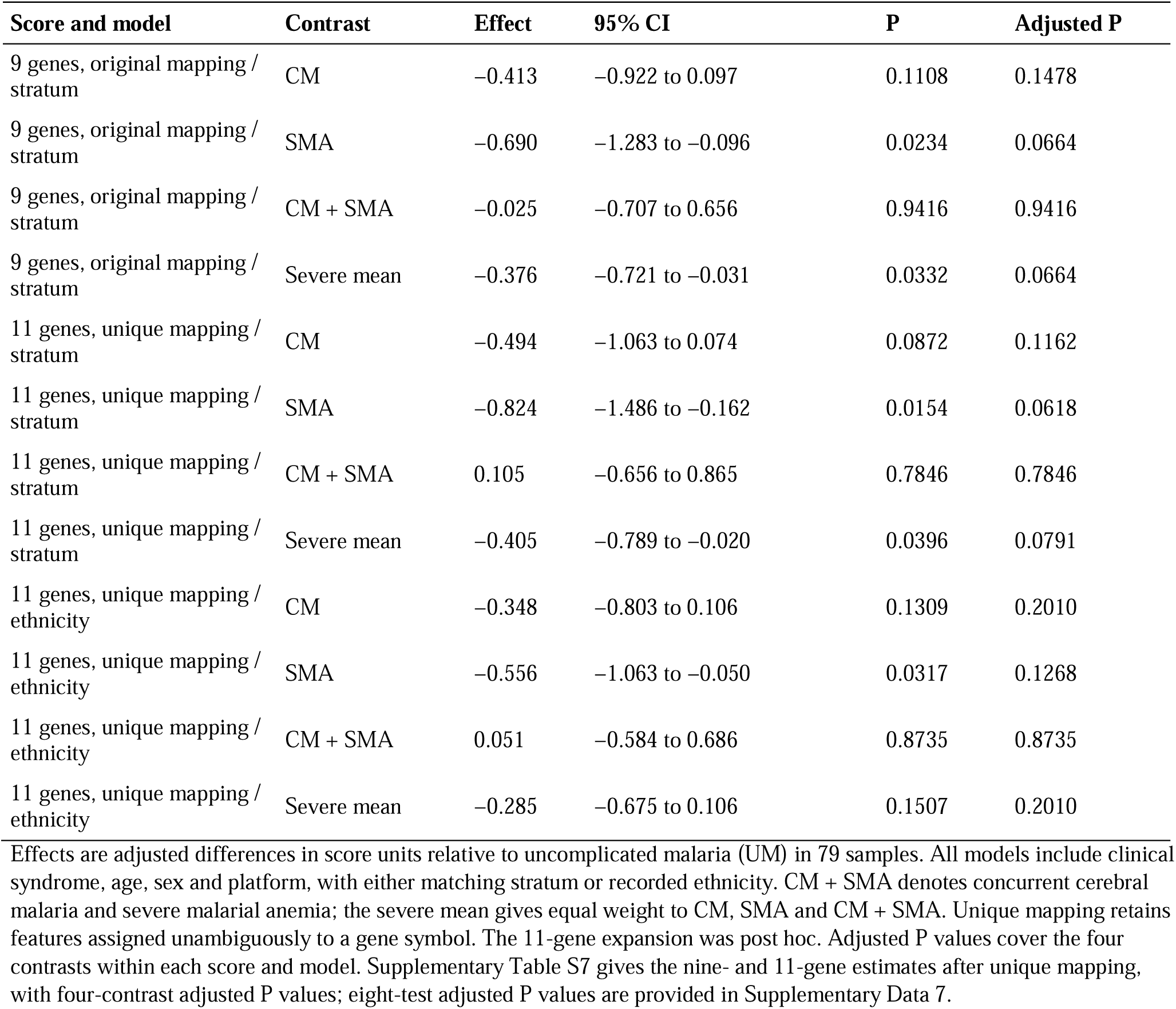
Whole-blood expression scores by clinical malaria syndrome.

| **Score and model** | **Contrast** | **Effect** | **95% CI** | **P** | **Adjusted P** |
|---|---|---|---|---|---|
| 9 genes, original mapping / stratum | CM | −0.413 | −0.922 to 0.097 | 0.1108 | 0.1478 |
| 9 genes, original mapping / stratum | SMA | −0.690 | −1.283 to −0.096 | 0.0234 | 0.0664 |
| 9 genes, original mapping / stratum | CM + SMA | −0.025 | −0.707 to 0.656 | 0.9416 | 0.9416 |
| 9 genes, original mapping / stratum | Severe mean | −0.376 | −0.721 to −0.031 | 0.0332 | 0.0664 |
| 11 genes, unique mapping / stratum | CM | −0.494 | −1.063 to 0.074 | 0.0872 | 0.1162 |
| 11 genes, unique mapping / stratum | SMA | −0.824 | −1.486 to −0.162 | 0.0154 | 0.0618 |
| 11 genes, unique mapping / stratum | CM + SMA | 0.105 | −0.656 to 0.865 | 0.7846 | 0.7846 |
| 11 genes, unique mapping / stratum | Severe mean | −0.405 | −0.789 to −0.020 | 0.0396 | 0.0791 |
| 11 genes, unique mapping / ethnicity | CM | −0.348 | −0.803 to 0.106 | 0.1309 | 0.2010 |
| 11 genes, unique mapping / ethnicity | SMA | −0.556 | −1.063 to −0.050 | 0.0317 | 0.1268 |
| 11 genes, unique mapping / ethnicity | CM + SMA | 0.051 | −0.584 to 0.686 | 0.8735 | 0.8735 |
| 11 genes, unique mapping / ethnicity | Severe mean | −0.285 | −0.675 to 0.106 | 0.1507 | 0.2010 |

Effects are adjusted differences in score units relative to uncomplicated malaria (UM) in 79 samples. All models include clinical syndrome, age, sex and platform, with either matching stratum or recorded ethnicity. CM + SMA denotes concurrent cerebral malaria and severe malarial anemia; the severe mean gives equal weight to CM, SMA and CM + SMA. Unique mapping retains features assigned unambiguously to a gene symbol. The 11-gene expansion was post hoc. Adjusted P values cover the four contrasts within each score and model. Supplementary Table S7 gives the nine- and 11-gene estimates after unique mapping, with four-contrast adjusted P values; eight-test adjusted P values are provided in Supplementary Data 7.

Recalculation after unique identifier mapping produced nearly identical nine-gene values (Pearson *r* = 0.99947; maximum absolute difference, 0.107 standardized-score units). In models adjusted for matching stratum, the SMA differences were −0.676 for the nine-gene panel and −0.824 for the 11-gene panel (adjusted *P* = 0.0675 and 0.0618). Replacing stratum with recorded ethnicity yielded differences of −0.500 and −0.556, respectively (adjusted *P* = 0.1277 and 0.1268). None of the 16 panel-by-contrast comparisons across the two covariate models was significant under either multiplicity correction (Supplementary Table S7; Supplementary Data 7).

## Discussion

Asymptomatic *P. falciparum* infection was associated with a monocyte transcriptional pattern that combined reduced antigen-presentation transcripts with increased expression of inflammatory and nucleotide-biosynthesis genes. The 41-gene CD16 signature included *S100A8* and *S100A9*, which encode the calcium-binding proteins that form calprotectin, and *IMPDH1*, which encodes inosine monophosphate dehydrogenase 1, an enzyme in guanine-nucleotide synthesis [13, 46]. Aggregate expression of 39 signature genes in CD14 monocytes established a shared component, while direct comparison of the two subsets identified nine gene-specific differences. Together, these results resolve coordinated responses across monocytes and selective differences in how individual genes respond to infection. Shahin et al. characterized substantial immune variation between Fulani and Mossi children [15], and Quin et al. identified infection-associated changes in translation, metabolism and chromatin-related expression in CD14-enriched monocytes from Fulani males aged 15–24 years [16]. Our analysis defines the component of infection-associated transcription with concordant directions across the two pediatric populations and directly compares responses within CD14 and CD16 subsets. The resulting pattern links antigen presentation, inflammatory regulation and nucleotide metabolism across population backgrounds.

Duncombe et al. identified a complement-associated transcriptional module, M2, enriched in CD16 monocytes and associated with asymptomatic parasitemia [20]. In our participant-level comparison, M2 and the 41-gene signature were modestly correlated, while M2 adjustment changed the signature’s infection association by only 2.52%. The absence of shared genes with M2 or M3 in the common expressed background further distinguishes their membership. Within this cohort, these results place the antigen-presentation and nucleotide-metabolism features of the 41-gene pattern alongside the complement-associated program described by Duncombe et al.

Cellular composition provides a separate level of interpretation. Duncombe et al. quantified the CD16 fraction within the monocyte compartment [20], whereas our models evaluated lineage proportions among retained immune cells or all quality-controlled cells. These denominators describe redistribution within monocytes and representation across the broader cell population, respectively. In the latter analyses, no lineage association remained significant after adjustment for age, sex and batch.

Reduced expression of HLA-*DMA*, *HLA-DPB1*, *HLA-DRA* and *HLA-DRB1* connects asymptomatic infection to successive steps in antigen presentation. *HLA-DMA* encodes a subunit of HLA-DM, which edits peptides loaded onto HLA class II molecules; HLA-DP and HLA-DR display these peptides to CD4 T cells [10, 11]. Lower expression of RFX-associated targets accompanied these changes, with the extensive overlap between *RFXANK* and *RFXAP* regulons identifying a common HLA class II transcriptional component. *HLA-DPB1* and *CALHM6* also differed significantly between the CD14 and CD16 infection responses. *CALHM6* encodes a channel implicated in myeloid–lymphoid communication: Danielli et al. demonstrated its role in ATP release at the macrophage–NK-cell synapse and the timing of NK-cell activation in a murine bacterial-infection model [47]. These associations prioritize peptide presentation and intercellular communication as biological features of the subset-dependent response.

The inflammatory pattern combined increased *S100A8* and *S100A9* expression with reduced *NLRP3*, *RIPK2* and selected chemokine transcripts. The *S100A8*–*S100A9* complex, calprotectin, can amplify innate inflammatory signaling through TLR4, with its activity regulated by calcium-dependent oligomerization [46]. Dooley et al. reported increased *S100A8*/*S100A9* and reduced HLA-DR, cytokine and chemokine expression during symptomatic malaria [22], placing related transcriptional features in both asymptomatic and symptomatic infection. Lower REL- and RELB-associated target expression adds an NF-κB-related component [48]. *NLRP3* encodes the sensor component of the *NLRP3* inflammasome, whose cytokine-processing function depends on priming and assembly [49]. The opposing directions of these transcripts describe selective regulation of inflammatory components rather than a uniform change in monocyte activation. Exposure context also matters: controlled infection of malaria-naive adults produced interferon-associated activation and enhanced antigen-presentation transcription [7].

Higher *IMPDH1* expression during asymptomatic infection implicates guanine-nucleotide biosynthesis, as IMP dehydrogenases catalyze the conversion of inosine monophosphate to xanthosine monophosphate at the first committed step in this pathway [13]. Guanine nucleotides contribute to RNA synthesis and intracellular signaling, making regulation of their supply relevant to the biosynthetic requirements of responding immune cells. The coexistence of higher *IMPDH1* RNA and lower antigen-presentation transcripts indicates divergent transcriptional regulation of biosynthetic and immune-effector components within the same monocyte compartment. Such relationships fit the integration of metabolism and myeloid function described in immunometabolic studies [14]. Hu et al., for example, demonstrated that *RFX5* couples HLA-DR expression to GLUD1-dependent adaptation to glucose deprivation in rheumatoid synovial macrophages [12].

Metabolic and chromatin-dependent regulation are interconnected mechanisms of innate immune memory [50], providing a biological context for the lower expression of *CHD1*, *KDM6B* and *H2AC25*, which encode chromatin-remodeling, histone-demethylation and nucleosomal components, respectively. Experimental malaria studies show that subsequent innate responses depend on the conditions of parasite exposure and restimulation. Guha et al. observed attenuated cytokine responses and reduced H3K4me3 enrichment at inflammatory cytokine promoters in parasite-restimulated monocyte-derived macrophages [8], whereas Schrum et al. found enhanced responses to TLR2 ligation after parasite-associated priming of adherent peripheral-blood mononuclear cells [9]. In returning travelers with acute falciparum malaria, previous exposure was associated with attenuated monocyte inflammatory responses and lower circulating proinflammatory chemokines [51]. These findings provide a framework for interpreting the chromatin-related transcripts observed during asymptomatic infection, with cellular differentiation, prior stimulation and subsequent challenge shaping myeloid responsiveness.

The convalescent analysis identified a temporal component in classical monocytes: *TNFSF15* expression increased between days 7 and 28, while *MT2A* and hemoglobin-associated *HBA1* RNA decreased. These paired changes occurred during recovery from symptomatic malaria, complementing the cross-sectional associations observed during asymptomatic infection. Their persistence across the reviewed annotation and Dooley et al.’s classical-monocyte assignments identifies a consistent direction of change within the available paired samples [22].

Whole-blood evaluation defined the clinical scope of the monocyte findings. The predefined 37-gene summary showed no detectable paired association with asymptomatic infection, and neither the nine-gene nor the post hoc 11-gene panel was significantly associated with severe malaria syndromes. Whole-blood expression integrates leukocyte and erythroid contributions, making cellular abundance and RNA content central to the aggregate signal [32, 52, 53]. Cerebral malaria and severe malarial anemia also differ in erythropoietic and NRF2-associated transcription [54]. Sobota et al. identified increased *MMP8*, *IL1R2* and *ARG1* expression across severe syndromes and erythrocyte-differentiation enrichment between cerebral malaria and severe anemia [23]. The present results establish infection-associated expression within monocyte subsets, while the evaluated whole-blood panels showed no corresponding adjusted association in the independent cohorts.

## Conclusion

Asymptomatic *P. falciparum* infection is associated with concordant monocyte transcription across Fulani and Mossi children, combining lower antigen-presentation transcripts with selective increases in inflammatory and nucleotide-biosynthesis transcripts. Direct subset comparisons identify *CALHM6* and *HLA-DPB1* among nine genes with different CD14 and CD16 responses, alongside a shared aggregate monocyte component. Lower HLA class II transcription alongside higher *S100A8*, *S100A9* and *IMPDH1* expression defines a selective reorganization of immune and biosynthetic gene expression within the monocyte compartment. These findings establish a cellular framework for investigating the relationships among antigen presentation, inflammatory regulation and nucleotide metabolism during asymptomatic parasitemia. The shared and subset-dependent responses provide specific entry points for mechanistic studies of HLA class II regulation, *CALHM6*-associated myeloid–lymphoid communication and guanine-nucleotide biosynthesis.

### Study Limitations

The cross-sectional design estimates associations with current infection, while population membership encompasses genetic, environmental and exposure-related variation. Concordance reflects shared effect directions; individual population-specific tests were not significant after multiple-testing correction. Functional and regulatory interpretations derive from RNA abundance and overlapping network-defined targets. Incomplete barcode correspondence prevented reconstruction of Shahin et al.’s reported cell subset, and CD14 annotations included classical-like and intermediate-like cells. Convalescent comparisons involved three or five paired participants, with unresolved cellular origins of hemoglobin-associated RNA.

Signature selection and M2 comparison used the same cohort, while overlapping datasets limited the independence of published-module comparisons. External evaluation was constrained by sample size, gene coverage and identifier mapping, including 14 whole-blood pairs evaluated with a 37-gene version and clinical panels of nine or 11 genes, with the expansion specified post hoc. Cohort- and lineage-specific standardization precludes direct comparison of score magnitudes, and nonsignificant external associations establish neither equivalence nor predictive performance.

## Data availability

Source datasets are available from GEO under GSE273781, GSE273785, GSE217930, GSE289197 and GSE230169. The processed longitudinal source object is available from Zenodo (doi:10.5281/zenodo.6973241). Supplementary Information contains Tables S1–S11 and Figs. S1–S6. Supplementary Datasets 1–9 are Excel workbooks containing selected numerical results. Supplementary Data 1–8 provide cohort and cell-selection metadata; discovery estimates and covariance; annotation and sampling sensitivities; composition results; pathway and regulon results; longitudinal comparisons; clinical scores; and identifier and source-publication comparisons, respectively. Supplementary Data 9 contains the monocyte-subset interactions, published-program comparisons, independent paired-score evaluation, model specifications, expression coverage and provenance records. Figure source data accompany the corresponding analyses.

## Code availability

Supplementary Code 1 contains the version 2.0.1 workflow, longitudinal cell-matching and paired-refit scripts, and the original figure-generation code. Supplementary Data 9 contains the subset-interaction, external normalized-expression and published-program extension code. Supplementary Code 2 contains the code and source values for Figure 3. Software-session records and model specifications accompany the analyses.

## Acknowledgments

The author acknowledges the investigators and participants of the original studies for making the data available for secondary research.

## Author contributions

OBM conceived and supervised the study, OBM, OF, AOA, MSA curated and analyzed the data, OBM, AKM, MCM, AOA, BR, SB, OH interpreted the findings, prepared the figures and tables, and OBM, AOA, BR, wrote the manuscript. OF, AOA, MSA, BNT, OO contributed to the manuscript revision. All authors revised and approved the final manuscript.

## Additional Information

Competing interests. The author declares no competing interests.

---

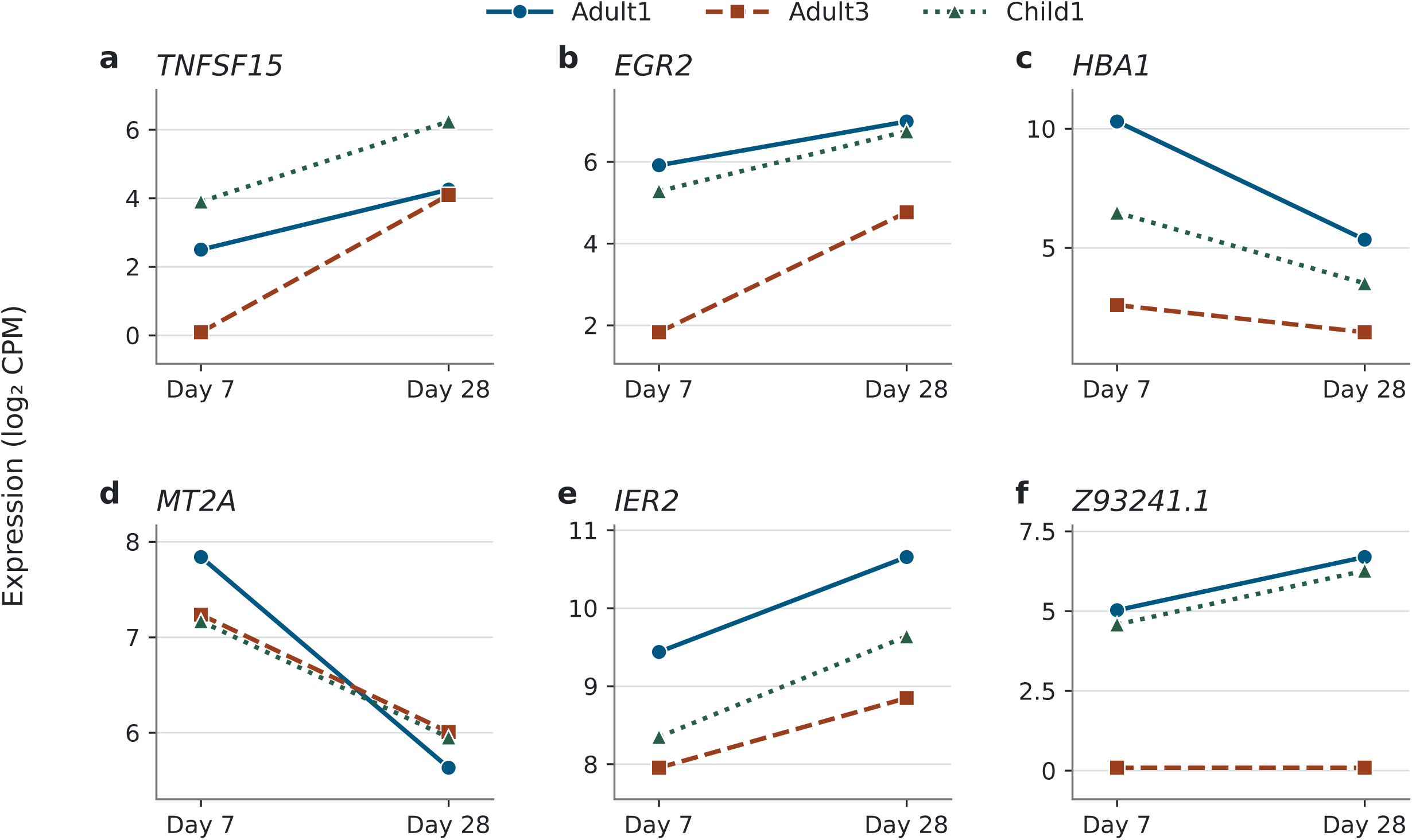

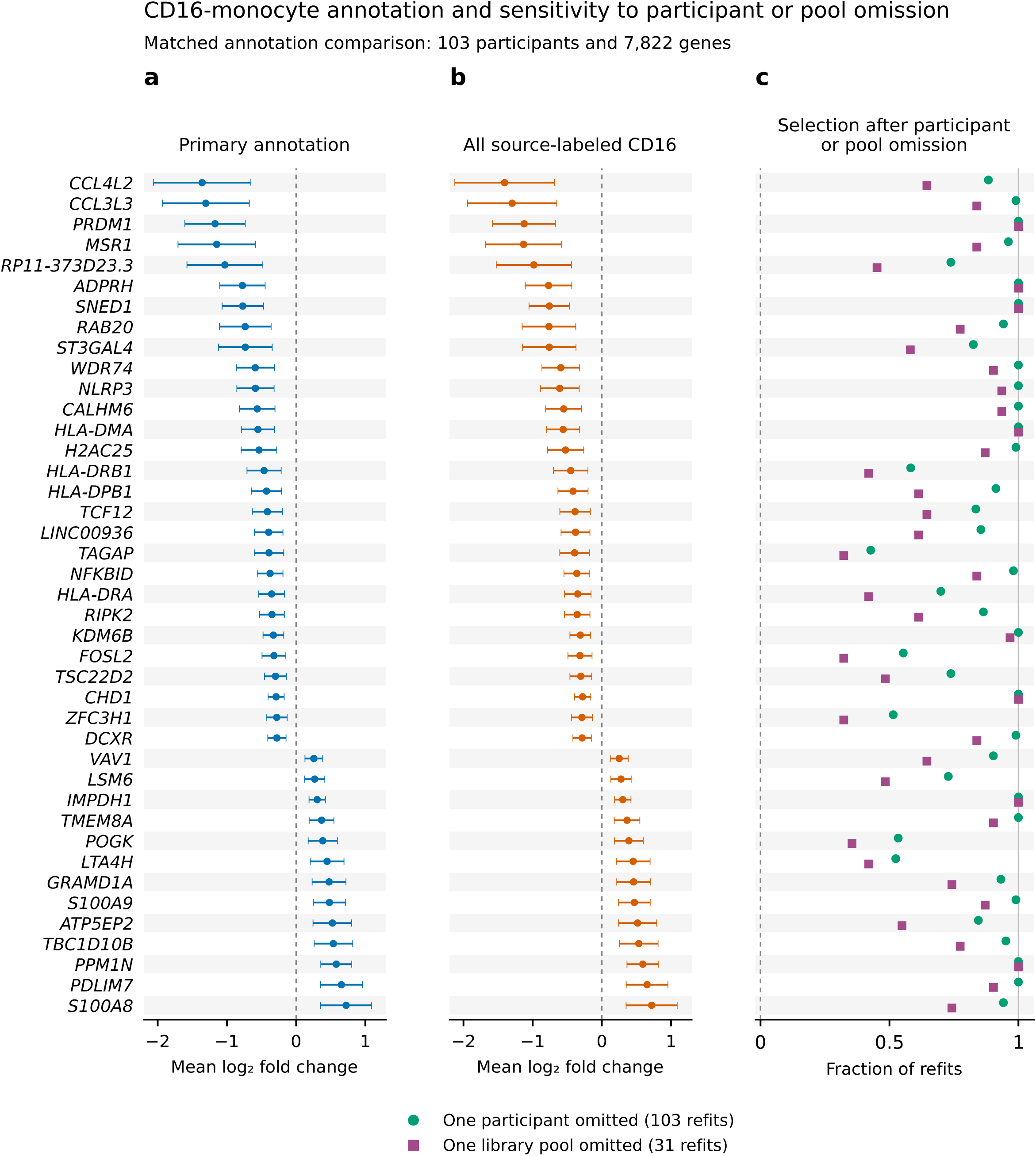

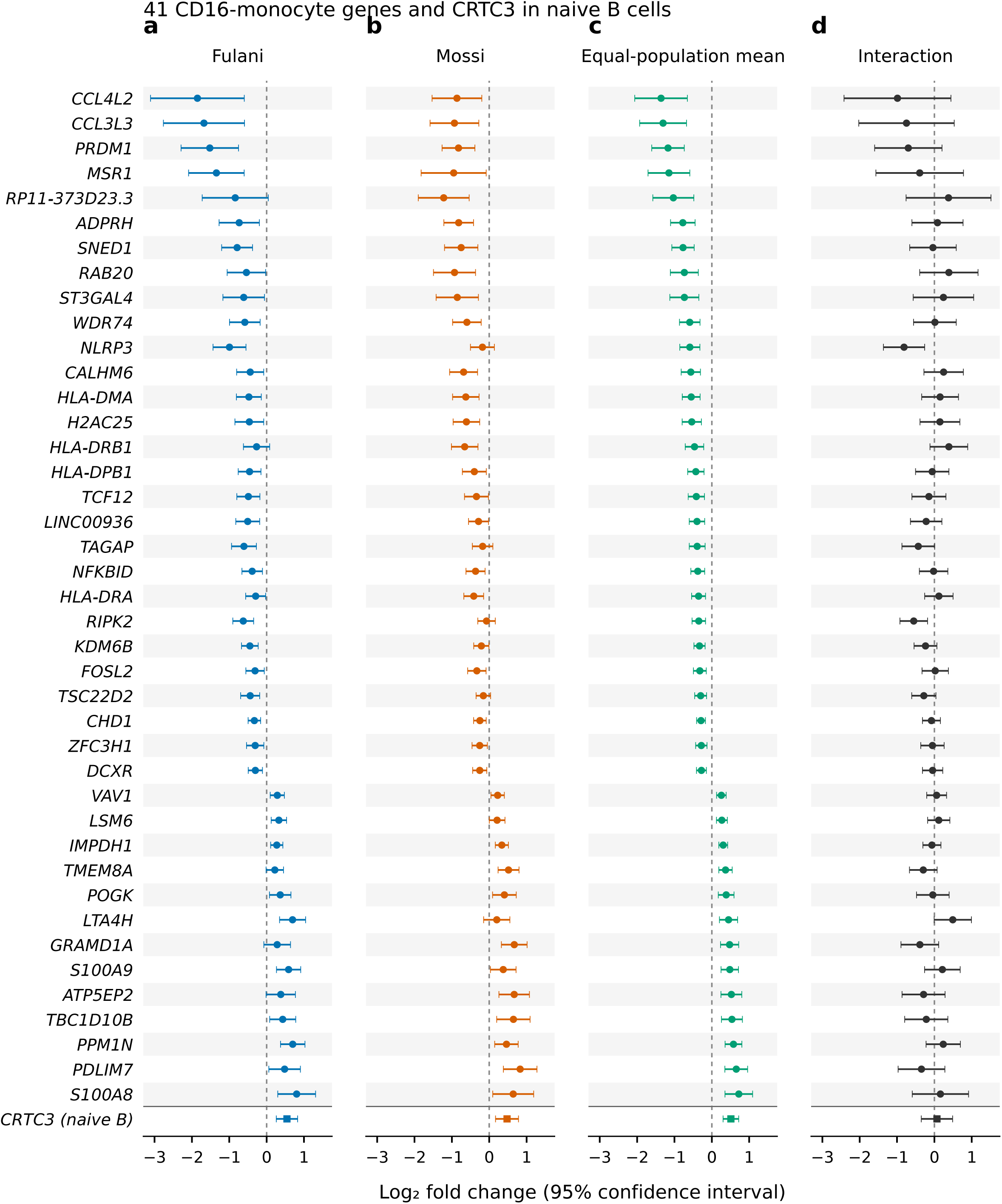

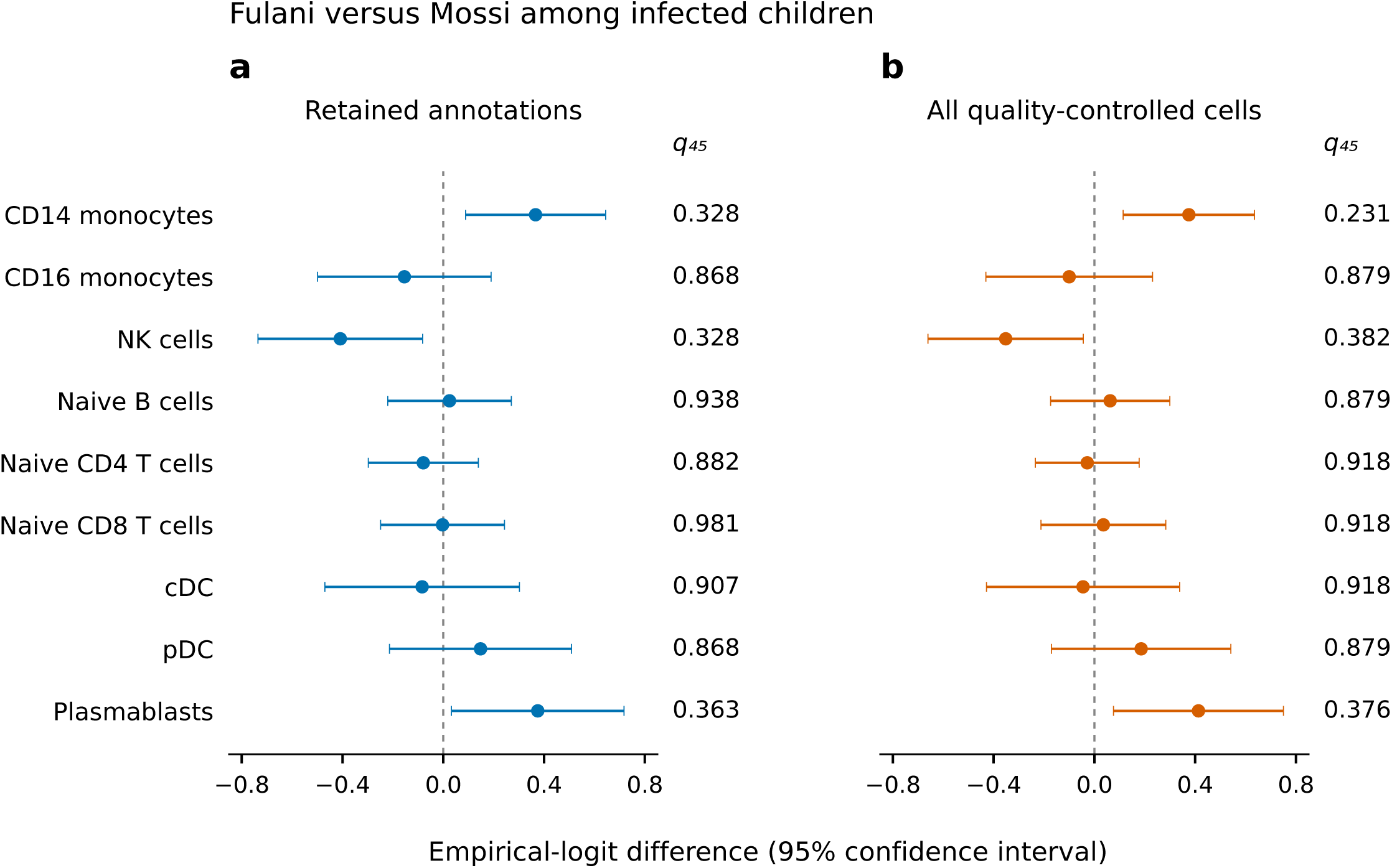

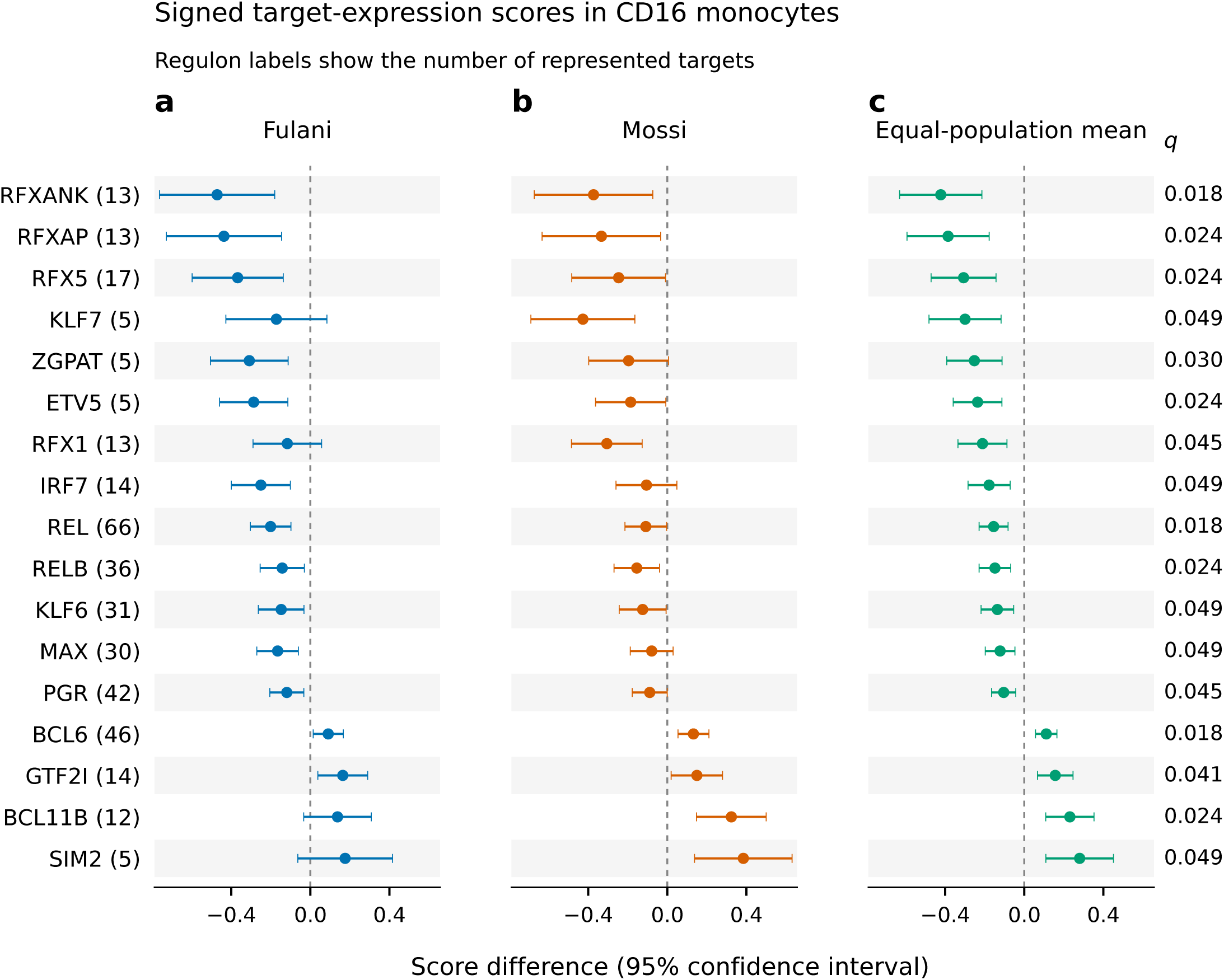

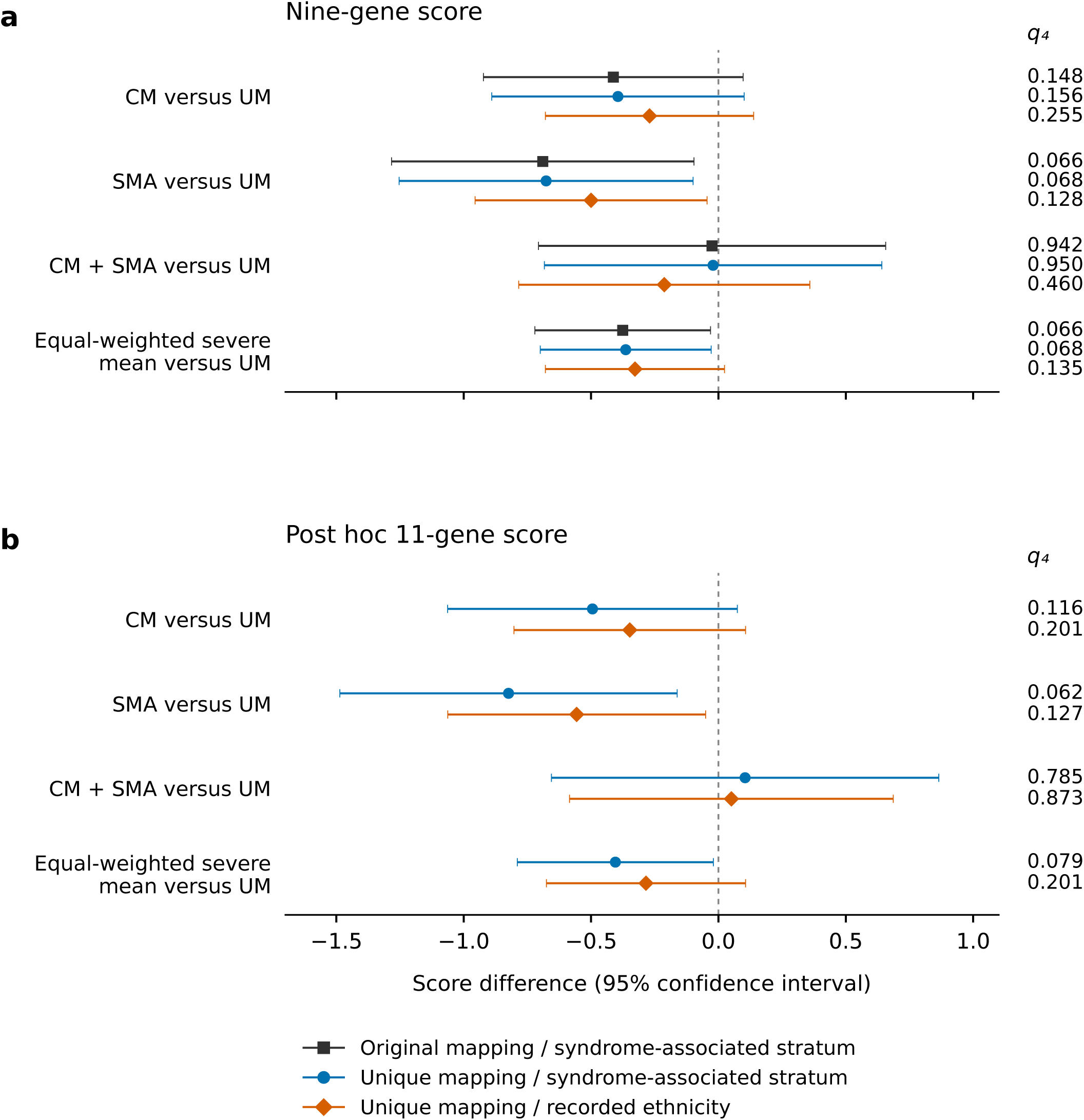

## Notes

### Competing Interest Statement

The authors have declared no competing interest.

